# Base editing rescues neural and diabetic phenotypes in preclinical models of Wolfram syndrome

**DOI:** 10.64898/2026.11.29.770016

**Authors:** Juan J. Gallardo Pinera, Christopher Lu, Zipeng Alex Li, Rohan Krishnamoorthi, Hong Nhung Phan, David P. Turicek, Yuanhang Li, Susan E. Maloney, Xiaoxiao Wan, Samagya Banskota, Fumihiko Urano

## Abstract

Wolfram syndrome is a monogenic syndromic disorder in which biallelic pathogenic variants in *WFS1* cause early-onset antibody-negative diabetes mellitus, optic atrophy, and progressive neurodegeneration. The cells that are affected are neurons and pancreatic β cells, two cell types with high secretory load. Current available treatments address the downstream consequences of *WFS1* dysfunction. More than two thirds of patients carry at least one allele that a base editor could in principle correct, and adenine base-editing targets outnumber cytosine targets by roughly five to one. Here we selected one severe pathogenic allele, *WFS1* c.1620G>A (p.W540*), as proof of concept that a single adenine base editing strategy can reach affected cell types. Screening editor-guide combinations identified a SpCas9-based ABE7.10 configuration that combined efficient correction with low bystander editing. Delivery of ABE7.10 as a ribonucleoprotein in engineered virus-like particles corrected the allele in patient-derived neural progenitor cells, increased *WFS1* transcript abundance, and reduced caspase-3/7 activity and reactive oxygen species without a detectable increase in editing at prioritized off-target loci. In neonatal mice, intracerebroventricular delivery of a dual-AAV corrected the orthologous allele in multiple brain regions, although the functional consequences of correction in the brain remain to be determined. In the pancreas, retrograde ductal infusion of the same base editor in 4-week-old mice corrected the allele predominantly in the endocrine compartment and substantially improved glucose tolerance to levels approaching those of wild-type controls. Together, these findings establish proof of concept for in vivo base editing to correct the underlying genetic cause of Wolfram syndrome and lay the foundation for developing therapies that address neurodegeneration and diabetes, with broader implications for other multisystem monogenic disorders.

**HIGHLIGHTS:**

- Adenine base editing corrects the *WFS1* W540* nonsense allele in patient-derived neural progenitors
- Virus-like particle-delivered editor lowers ROS and caspase-3/7 activity in *WFS1*-mutant NPCs
- *In vivo* base editing corrects *Wfs1* W542* in the brain and pancreatic samples
- Pancreas-specific intraductal ABE7.10 delivery improves glucose tolerance in *Wfs1* mutant mice

**eTOC blurb / In Brief:** Gallardo Pinera, Lu, and colleagues show that one adenine base editing strategy corrects a base-editable *WFS1* allele in both cell types that Wolfram syndrome destroys. In patient-derived neural cells, correction raises *WFS1* transcript and lowers cellular stress and apoptosis. In mice carrying the orthologous allele, delivery to the brain corrects the mutation across multiple regions, while intraductal delivery to the pancreas restores glucose tolerance to the level of healthy controls.

## INTRODUCTION

Wolfram Syndrome (WS) is a rare, autosomal recessive, progressive neurodegenerative disorder characterized by early-onset, autoantibody-negative, insulin-requiring diabetes mellitus and optic nerve atrophy^1,2^. Additional manifestations may include arginine vasopressin deficiency, sensorineural hearing loss, neurogenic bladder, and brainstem and cerebellar atrophy^1,2^. The disease is associated with premature mortality, with a historically reported median age of death of approximately 30 years, although the age of onset, clinical severity, and disease progression vary among individuals^2,3^. Most cases of WS are caused by biallelic loss-of-function variants in *WFS1,* which encodes a transmembrane protein localized primarily to the endoplasmic reticulum (ER)^4,5^. *WFS1* contributes to ER calcium homeostasis, ER-to-Golgi trafficking, and regulation of the unfolded protein response^1,6–8^. Loss of WFS1 function results in unresolved ER stress, disrupted ER–mitochondrial calcium homeostasis, mitochondrial dysfunction, and activation of apoptotic pathways^6,8,9^. Cells with high secretory and metabolic demands, particularly pancreatic β cells, retinal ganglion cells, and other neurons, are especially vulnerable to WFS1 dysfunction, contributing to the progressive multisystem manifestations of WS^1^.

Despite advances in understanding the molecular mechanisms underlying WS, current treatments remain primarily supportive and do not address the underlying genetic defect or prevent disease progression^1^. More recently, small molecule therapies targeting ER proteostasis have shown encouraging clinical data, suggesting that the combination of taurursodiol and sodium phenylbutyrate may stabilize or improve visual function and preserve β-cell function^1,10^.

However, these therapies primarily target downstream consequences of *WFS1* dysfunction rather than the underlying genetic cause. Direct correction of pathogenic *WFS1* variants therefore represents a fundamentally different therapeutic strategy with the potential to address the disease at its source.

The monogenic basis of WS and the shared molecular consequences of *WFS1* deficiency across affected tissues make WS an attractive candidate for precision genome editing^1,11^. Base editing enables targeted nucleotide substitutions without requiring double-strand DNA breaks or donor DNA templates^12,13^ and has demonstrated therapeutic potential in several monogenic disorders^14–17^. Adenine and cytosine base editors mediate A•T-to-G•C and C•G-to-T•A conversions, respectively, enabling correction of pathogenic single-nucleotide substitutions amenable to these conversions^12,13^. Unlike gene supplementation, correction of pathogenic variants at the endogenous WFS1 locus offers the potential to restore the native coding sequence while preserving physiological regulation of gene expression. Furthermore, by avoiding targeted DNA double-strand breaks, base editing may reduce the risk of unintended insertions, deletions, and large genomic rearrangements^12,13,18^.

Genotype-phenotype studies have shown that individuals carrying two nonsense or frameshift WFS1 alleles develop diabetes mellitus and optic atrophy earlier than individuals carrying fewer such alleles, underscoring the importance of developing therapeutic strategies for severe loss-of-function variants^19^. A fundamental question is whether precise correction of a pathogenic WFS1 variant can restore WFS1 function and ameliorate disease-associated phenotypes across multiple affected organ systems. Addressing this question requires not only efficient and precise genome editing, but also effective delivery of base editors to disease-relevant tissues, particularly the central nervous system, visual system, and pancreas^1,6,8^.

Here, we sought to establish a proof of concept for adenine base editing as a therapeutic strategy for WS by targeting the human WFS1 c.1620G>A (p.Trp540Ter; W540*) nonsense variant and the corresponding mouse Wfs1 p.Trp542Ter (W542*) variant. We designed complementary studies using patient-derived induced pluripotent stem cell (iPSC)-derived neural progenitor cells and a homozygous Wfs1 W542* knock-in mouse model. Using engineered virus-like particles (eVLPs) and dual adeno-associated viral (AAV) vectors, we investigated whether a base editing strategy could correct pathogenic WFS1 variants in human cells and disease-relevant tissues in vivo. We further sought to determine whether genetic correction could ameliorate cellular abnormalities and metabolic manifestations of WS while maintaining editing specificity. The overarching objective of this study was to establish a scientific foundation for developing gene correction therapies that target the underlying genetic cause of WS and potentially other multisystem monogenic syndromic disorders.

## RESULTS

### WS International Registry analysis identifies a substantial patient population addressable by base editing

To assess the potential of base editing to treat WS, we analyzed the distribution of pathogenic *WFS1* variants in patients enrolled in the WS and related disorders International Registry and Clinical Study. The cohort comprised of 231 patients and the patients were classified according to their variant combinations, including nonsense/nonsense (10 patients, 4.3%), missense/missense (69 patients, 29.9%), nonsense/missense (24 patients, 10.4%), missense/other (20 patients, 8.7%), nonsense/other (53 patients, 22.9%), and other/other (55 patients, 23.8%) (Fig. 1a). Our analysis identified 68.5% of the patient cohort as potentially amenable to base editing (Fig. 1a). Among the mutations classified as base editing targets, 135 (84.9%) are adenine base editor (ABE) targets and 24 (15.1%) to cytosine base editor (CBE) targets. These findings suggest that base editing could address a substantial proportion of patients with WS, with ABEs targeting the majority of variants classified as base-editable. We therefore selected the *WFS1* c.1620G>A (p.W540*) nonsense variant, a severe loss-of-function variant, for proof-of-concept studies to investigate whether precise correction could restore WFS1 function and ameliorate disease-associated phenotypes.

**Figure 1.**
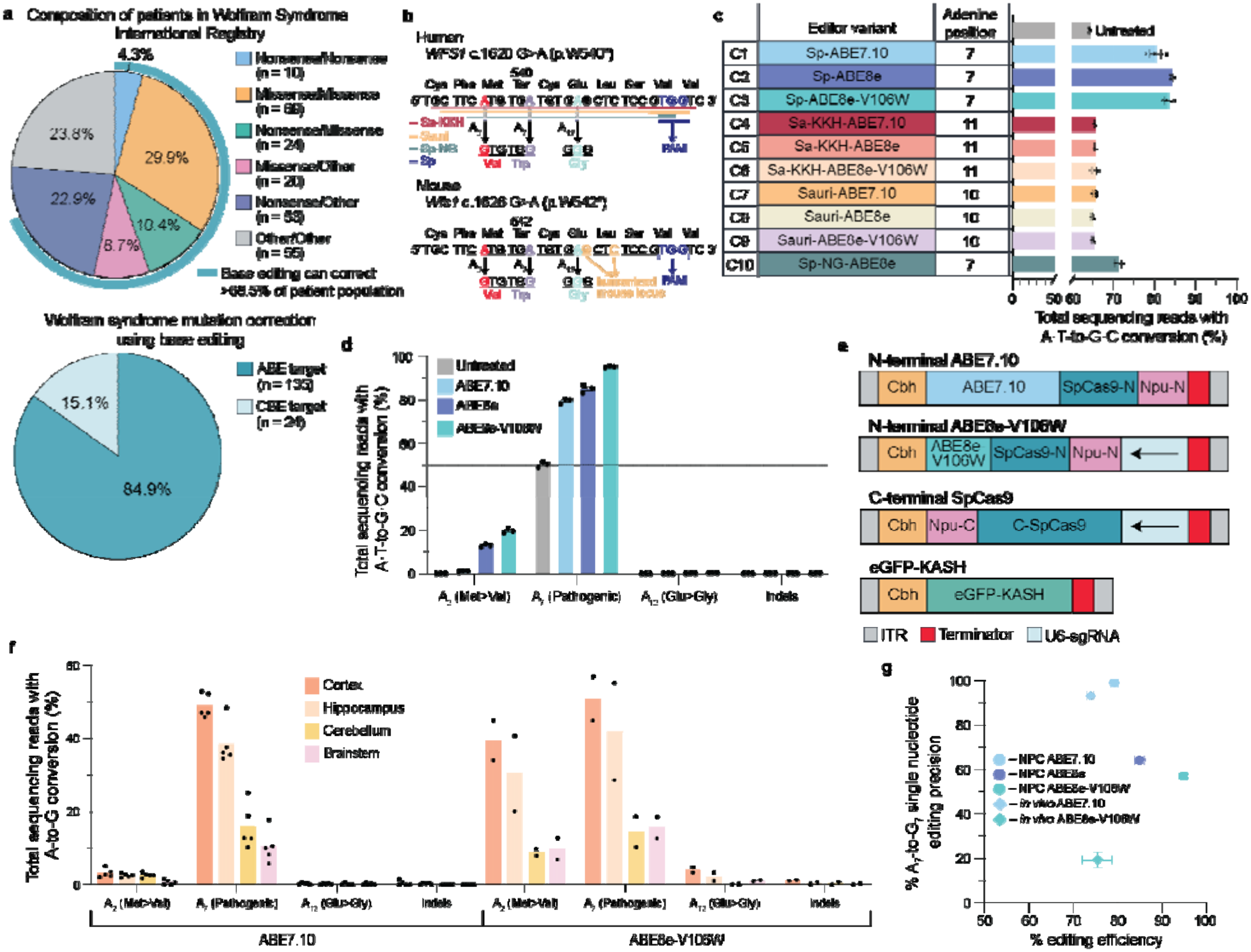
A base editing strategy for the WFS1 c.1620G>A (p.W540*) (**a**) Composition of the WS International Registry cohort by variant-pair class (*n* = 231 patients), and the proportion of base-editable alleles assignable to adenine versus cytosine base editors (*n* = 159 alleles classified as base-editing targets). (**b**) Strategy for screening ABEs with SpCas9, SpCas9-NG, SaCas9-KKH, and SauriCas9 to correct the human *WFS1* c.1620G>A (p.W540*) and using ABE-SpCas9 to correct the mouse *Wfs1* c.1626G>A (p.W542*) pathogenic variant. Non-synonymous bystander edits are highlighted and protospacer sequences are underlined. (**c**) Adenine base editing of the pathogenic target in the W540* HEK293T line across ten editor-guide configurations (C1–C10), pairing ABE7.10, ABE8e, or ABE8e-V106W with SpCas9, SpCas9-NG, SaCas9-KKH, or SauriCas9 guides that place the target adenine at protospacer position 7, 7, 11, or 10, respectively. Bars show percent A•T-to-G•C conversion at the pathogenic adenine for plasmid-transfected cells against untreated controls 2 days after transfection. (**d**) Assessment of adenine base editing on genomic DNA in patient-derived WS NPCs with 100X concentrated ABE-eVLP. Editing efficiency was measured 2 days after ABE-eVLP transduction. (**e**) Schematic of the dual AAV vector system: the ABE7.10 and ABE8e-V106W base editors split into N-terminal and SpCas9 C-terminal halves reconstituted by the *Nostoc punctiforme* DnaE intein, and the separate EGFP–KASH reporter vector used to label transduced nuclei for fluorescence-activated nuclei sorting. ITR (inverted terminal repeats). (**f**) Comparison of base editing in cortex, hippocampus, cerebellum, and brainstem treated by dual AAV-PHP.eB delivery of ABE7.10 and ABE8e-V106W to homozygous *Wfs1* W542* mutant mice at P0–P1 by ICV injection. Editing efficiency of on-target (A7) and bystander (A2, A12) with indel frequency were measured 4 weeks after injection by fluorescence-activated nuclei sorting of EGFP–KASH^+^ nuclei. (**g**) Plot of overall base editing efficiency against A7-to-G7 single nucleotide editing precision of the pathogenic mutation by the indicated ABE variant in patient-derived WS NPCs edited using ABE-eVLP and *in vivo* using dual AAV-PHP.eB delivery of ABE. Dots indicate values from *n* = 3 independent replicates (**c, d**) and for individual mice (**f**). Bars indicate the mean; error bars represent standard error of the mean (s.e.m). Base editing efficiencies shown reflect the frequency of the intended base editing outcome with no indels.

### Development and selection of an adenine base editing strategy to correct *WFS1* c.1620G>A (p.W540*)

To develop a base editing strategy targeting the *WFS1* c.1620G>A (p.W540*) nonsense variant, we first generated a mutant W540* HEK293T cell line using prime editing (Extended Data Fig. 1a). Following single-cell isolation and genotyping of more than 30 clones, we identified a clone carrying the W540* variant in one of three *WFS1* alleles, which we selected for initial editor screening (Extended Data Fig. 1b). We designed guide RNA (sgRNAs) compatible with *Streptococcus pyogenes* Cas9 (SpCas9)^20,21^, the PAM-relaxed SpCas9-NG variant^22^, engineered *Staphylococcus aureus* Cas9 (SaCas9-KKH)^23^, and *Staphylococcus auricularis* Cas9 (SauriCas9)^24^, positioning the pathogenic adenine within their respective editing windows (Fig. 1b). We evaluated ten base editing configurations comprising combinations of these Cas9 variants and three adenine deaminase variants: ABE7.10^13^, ABE8e^25^, and ABE8e-V106W^25^.

Initial screening identified several editors capable of correcting the pathogenic W540* allele, with the most efficient strategy achieving 84% correction at the target adenine (A7) (Fig. 1c). Among the tested configurations, SpCas9-based ABEs yielded the highest correction efficiencies. Based on these results, we selected ABE7.10-SpCas9, ABE8e-SpCas9, and ABE8e-V106W-SpCas9 for further evaluation.

We next evaluated these three ABE strategies in iPSC-derived NPCs from a patient carrying the W540* nonsense variant in trans with a frameshift variant in *WFS1*. We generated ABE-eVLPs to deliver ABE7.10-SpCas9, ABE8e-SpCas9, and ABE8e-V106W-SpCas9 as ribonucleoprotein complexes to patient-derived WS NPCs (Extended Data Fig. 2a). Consistent with the results in mutant HEK293T cells, both ABE8e-SpCas9 and ABE8e-V106W-SpCas9 achieved greater than 84% correction at the target adenine (A7), with ABE8e-V106W-SpCas9 yielding the highest correction efficiency of approximately 95%. In contrast, ABE7.10-SpCas9 achieved approximately 80% correction at A7 with only approximately 1% bystander editing at A2, whereas both ABE8e variants exhibited over 10-fold higher levels of bystander editing (Fig. 1d, Extended Data Fig. 2b). These findings revealed a trade-off between on-target editing efficiency and bystander editing among the three editors. Given their distinct on-target correction efficiencies and bystander-editing profiles, we selected ABE8e-V106W-SpCas9 and ABE7.10-SpCas9 for preliminary evaluation of editing specificity *in vivo*.

We generated a homozygous *Wfs1* knock-in mouse model in 129Sv/Ev background carrying the W542* nonsense variant, corresponding to the human W540* variant. Using CRISPR–Cas9-mediated homology-directed repair, we introduced the pathogenic variant together with patient-specific nucleotide substitutions surrounding the target site, allowing the same guide RNA to recognize both the human and mouse alleles^26^ (Fig. 1b). We used a previously established dual AAV system encoding ABE7.10-SpCas9 and ABE8e-V106W-SpCas9 as N- and C-terminal halves that are reconstituted through protein trans-splicing mediated by the split DnaE intein from *Nostoc punctiforme* (Npu)^27,28^ (Fig. 1e). To assess initial *in vivo* editing efficiency, we administered dual AAV vectors at a total dose of 1 × 10¹¹ vector genomes (vg) per mouse (4 × 10¹ vg each of the N-terminal and C-terminal ABE-AAVs and 2 × 10¹ vg of EGFP–KASH (Klarsicht/ANC-1/Syne-1 homology domain) to mark nuclei of AAV transduced cells in neonatal (P0) mice via intracerebroventricular (ICV) injection, a method of direct injection into the cerebrospinal fluid that bypasses the blood–brain barrier^28,29^. Both editors achieved correction of the pathogenic *Wfs1* allele across multiple brain regions, demonstrating the feasibility of ABE-mediated editing *in vivo* (Fig. 1f). In EGFP–KASH^+^ cortical nuclei, ABE7.10-SpCas9 and ABE8e-V106W-SpCas9 achieved similar on-target editing efficiencies of approximately 47% and 52%, respectively (Fig. 1f). However, ABE8e-V106W-SpCas9 produced substantially higher bystander editing at A2, exceeding 40% in the cortex, whereas ABE7.10-SpCas9 exhibited <3% bystander editing across the examined brain regions.

Bystander editing at A2 introduces a missense substitution (p.M539V, ATG>GTG) that has not been reported in ClinVar^30^ but is predicted to have an intermediate effect on protein conservation and deleteriousness by the variant classification algorithms tested^31–33^. Given the potential consequences of the p.M539V bystander substitution, we compared the precision of single-nucleotide correction between the two editors. Notably, ABE7.10-SpCas9 achieved approximately 93% editing precision *in vivo* compared to 19% for ABE8e-V106W-SpCas9 (Fig. 1g). This difference was consistent with the editing profiles observed in patient-derived WS NPCs, in which ABE7.10-SpCas9 achieved approximately 99% editing precision, compared with 65% and 57% for ABE8e-SpCas9 and ABE8e-V106W-SpCas9, respectively (Fig. 1g).

Together these findings supported the selection of ABE7.10-SpCas9 for subsequent functional rescue studies *in vitro* and *in vivo* studies based on its substantially higher editing precision.

### Adenine base editing ameliorates disease-associated cellular phenotypes in patient-derived neural progenitor cells

Having identified ABE7.10-SpCas9 as the preferred editor based on its high editing precision and minimal bystander editing, we next investigated whether correction of the pathogenic W540* variant could restore *WFS1* expression and ameliorate disease-associated cellular phenotypes in patient-derived WS NPCs. Following genomic correction (Extended Data Fig. 2c), sequencing of *WFS1* cDNA revealed an increase in reads carrying the wild-type nucleotide from approximately 14% in untreated patient-derived WS NPCs to 70% in edited NPCs (Fig. 2a). RT-qPCR analysis further showed an approximately 1.6-fold increase in *WFS1* transcript abundance after editing (*p* = 0.0171) (Fig. 2b). Consistent with these findings, immunofluorescence analysis showed 1.3-fold increased WFS1 protein staining in edited NPCs compared with untreated patient-derived WS NPCs (*p* = 0.0113) (Fig. 2c, 2d, Extended Data Fig. 2d).

**Figure 2.**
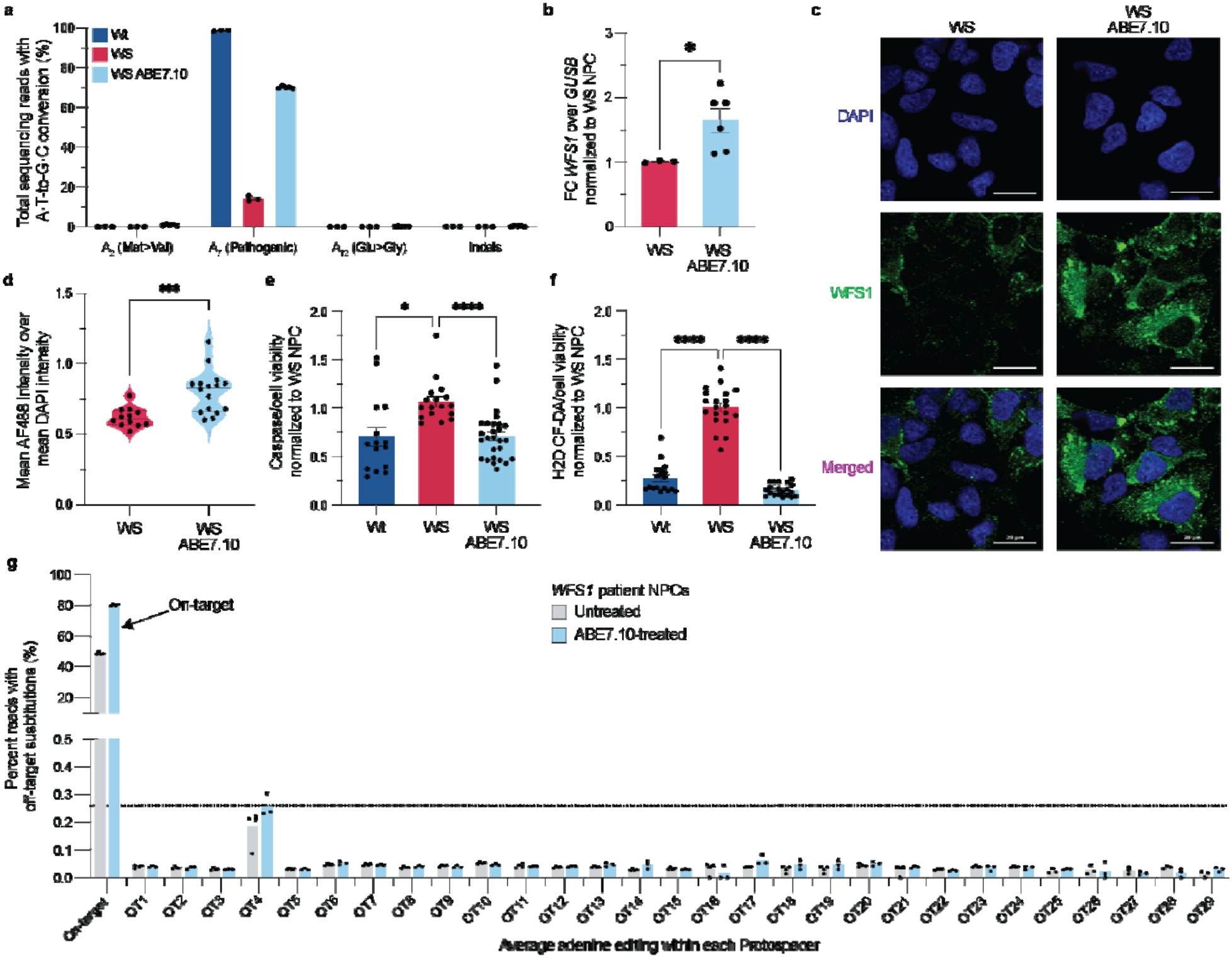
Base editing improves cell-health measures in patient-derived WS NPCs without detectable editing at prioritized off-target loci. (**a**) Assessment of adenine base editing on cDNA in patient-derived WS NPCs transduced with ABE7.10-SpCas9 eVLP. Editing efficiency was measured 3 days after ABE-eVLP transduction. (**b**) *WFS1* transcript abundance measured by RT-qPCR in edited WS patient-derived WS NPCs (*n* = 6), expressed as fold change (FC) relative to the WS patient-derived WS NPCs (*n* = 3) with ΔΔCt, normalized to GUSB. WS vs WS treated with ABE7.10: *p* = 0.0171. Statistical analysis by normal unpaired t-test with Welch’s correction. (**c**) Representative images from immunofluorescence imaging of WFS1 in patient-derived WS NPCs treated with ABE7.10. WFS1 was detected using primary antibody binding to N-terminus of WFS1 protein and fluorophore-conjugated secondary antibody to assess recovery of WFS1 protein expression. WFS1 protein is shown in green and nuclei stained with DAPI (blue). Representative images are shown; scale bars, 20 µm. (**d**) Immunofluorescence analysis of mean AF488 intensity over mean DAPI intensity in patient-derived WS NPCs (WS *n* = 12; WS treated with ABE7.10 *n* = 16). WS vs WS treated with ABE7.10: *p* = 0.0113. More than 50 cells were imaged and analysed from *n* = 4 randomly sampled slides areas from *n* = 3–4 biological replicates. Statistical analysis by normal unpaired t-test with Welch’s correction. Solid line indicates the mean and dashed lines indicate the first and third quartiles. (**e**) Caspase-3/7 activity normalized to cell viability and FC relative to patient-derived WS NPCs (Wt *n* = 15; WS *n* = 17; WS treated with ABE7.10 *n* = 27). Wt vs WS: *p* = 0.0131; WS vs WS treated with ABE7.10: *p* < 0.0001; Wt vs WS treated with ABE7.10: *p* > 0.9999. Statistical analysis by Brown-Forsythe and Welch ANOVA with Dunnett’s T3 multiple: W(2, 30.09) = 13.15, *p* < 0.0001. (**f**) ROS levels normalized to cell viability and FC relative to patient-derived WS NPCs (Wt *n* = 18; WS *n* = 20; WS treated with ABE7.10 *n* = 20). Wt vs. WS: *p* < 0.0001; Wt vs. WS ABE7.10: *p* = 0.0125; WS vs. WS ABE7.10: *p* < 0.0001. Statistical analysis by Brown-Forsythe and Welch ANOVA with Dunnett’s T3 multiple: W(2, 29.01) = 150.5, *p* < 0.0001. (**g**) Amplicon sequencing at the on-target site and at 29 nominated, priority 1 off-target loci (OT1–OT29) in ABE7.10 treated or untreated patient-derived WS NPCs. Base editing percentages represent the frequency of the intended base editing outcome with no indels averaged across all the adenines present in A2–A12. Dots represent the average of *n* = 3–4 technical replicates in **b**; in **a**, **f**, and **g**, dots represent individual biological replicates; in **d** dots represent values calculated from individual images. Bars indicate the mean; error bars represent s.e.m.

We next assessed whether W540* correction reduced apoptosis-associated caspase activity. When normalized to cell viability, untreated patient-derived WS NPCs exhibited significantly higher caspase-3/7 activity at 1.06 than wild-type NPCs at 0.70 (*p* = 0.0131). Notably, ABE7.10 treatment reduced normalized caspase-3/7 activity to levels 0.71 (*p* < 0.0001 versus untreated WS NPCs), while not being significantly different from levels observed in wild-type NPCs (*p* >0.9999) (Fig. 2e). We also assessed intracellular oxidative stress using the ROS-sensitive fluorescent probe CM-H2DCFDA. Untreated patient-derived WS NPCs exhibited 5-fold elevated ROS-associated fluorescence compared to wild-type controls (*p* < 0.0001). Following ABE7.10 treatment, ROS-associated fluorescence decreased by approximately 85% (*p* < 0.0001), reaching levels below those observed in wild-type controls (*p* = 0.0125) (Fig. 2f). Together, these findings demonstrate that ABE7.10-mediated correction of the pathogenic W540 allele increases *WFS1* transcript- and protein-expression and ameliorates apoptosis- and oxidative stress-associated cellular phenotypes in patient-derived WS NPCs.

### No significant increase in editing was detected at the tested priority off-target loci

To assess editing specificity of our ABE7.10-SpCas9 editor and W540* guide RNA design, we developed a computational pipeline to nominate and prioritize potential genomic off-target sites for experimental validation in patient-derived WS NPCs (Extended Data Fig. 3a). Specifically, using GuideScan2^34^, IDT in silico^35^, and CRISPRseek^36^ we identified 1795, 99, and 322 candidate off-target sites, respectively (Extended Data Fig. 3b). Candidate sites were then prioritized based on the potential functional impact using genomic annotation data, sequence similarity to the W540 guide RNA, and agreement among prediction tools, resulting in 30 candidate loci that were classified as priority 1, 165 as priority 2, and 1,691 as priority 3 loci (Extended Data Fig. 3c). Among the 30 priority 1 off-target sites, two were located in exonic regions, 15 in intronic regions, and 13 in intergenic regions (Extended Data Fig. 3d).

After excluding one duplicate locus on the X chromosome, we performed targeted amplicon sequencing at 29 priority 1 sites in untreated and ABE7.10-SpCas9 treated patient-derived WS NPCs. Notably, no statistically significant increase in editing was detected at any of the 29 sites following ABE7.10 treatment compared to untreated controls (Fig. 2g). Together, these findings support the specificity of ABE7.10-Sp Cas9-mediated W540* correction.

### Intraductal delivery of the ABE7.10 corrects *Wfs1* W542 in the pancreas and improves glucose tolerance in mice

We next investigated whether ABE7.10-mediated correction could improve glucose tolerance in homozygous *Wfs1* W542* mice. We packaged the previously established split intein ABE7.10-SpCas9 system into dual AAV-KP1 vectors, selected for their reported endocrine pancreas tropism and enhanced transduction efficiency in human islet cells^37^. Both vectors were delivered by retrograde intraductal infusion into the pancreas of 4-week-old homozygous *Wfs1* W542* mice at a dose of 5.0 × 10^10^ vg per vector (1 × 10¹¹ vg per mouse), with sham-operated wild-type and mutant littermates serving as controls (Fig. 3a).

**Figure 3.**
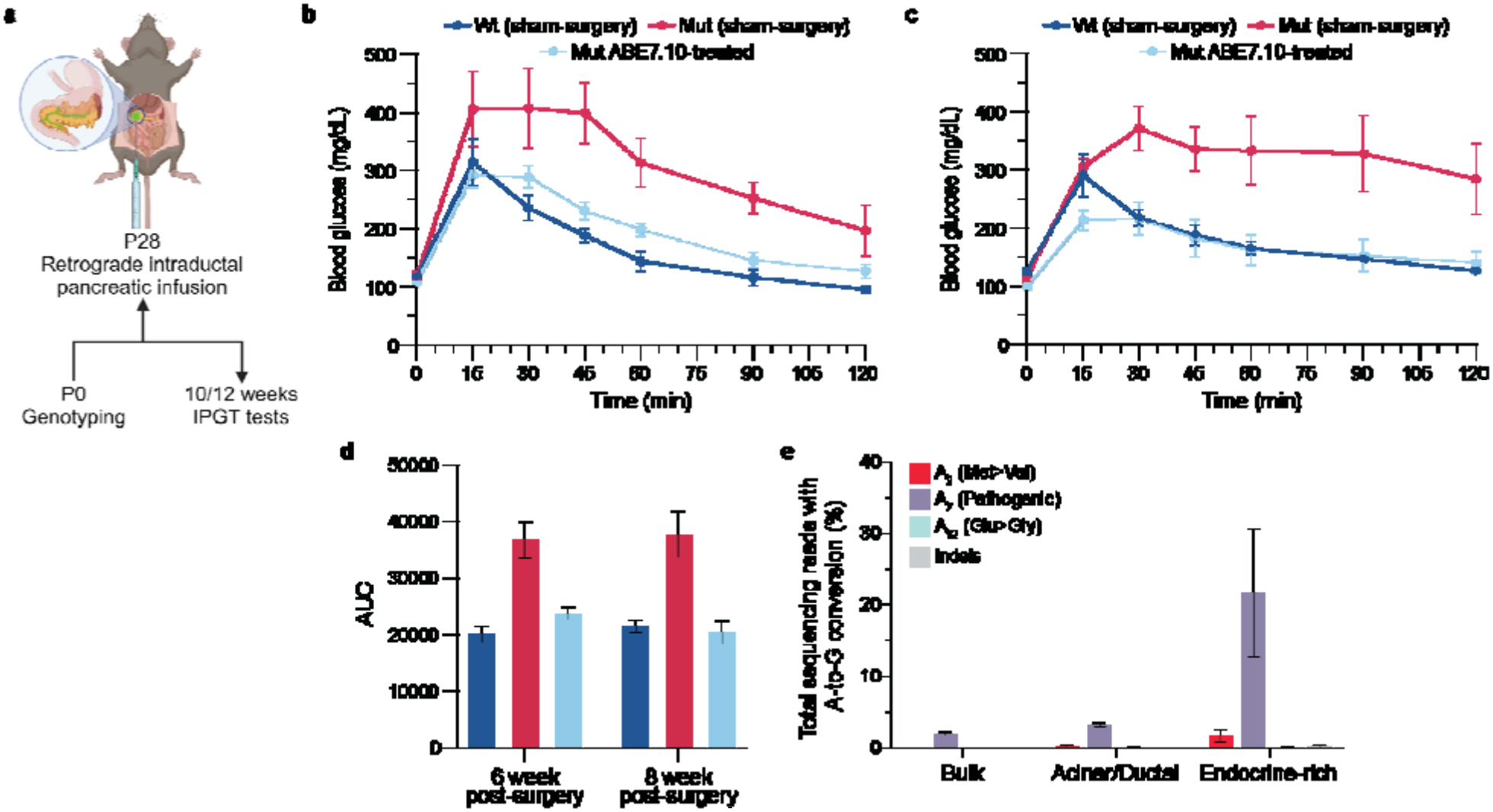
Intraductal delivery of ABE7.10 improves glucose tolerance in homozygous *Wfs1* W542* mutant mice. (a) Schematic of retrograde intraductal pancreatic infusion of P28 homozygous Wfs1 W542* (Mut) mice with dual AAV-KP1 delivery of ABE7.10 to correct the Wfs1 W542* pathogenic allele in the pancreas. IPGT testing was performed at 10 and 12 weeks of age (6 and 8 weeks after intraductal surgery). **(b)** Blood glucose during an intraperitoneal glucose tolerance test (IPGTT) at 10 weeks of age (6 weeks after intraductal surgery) in sham-operated wild-type (Wt, *n* = 5), sham-operated mutant (Mut, *n* = 4), and ABE7.10-treated mutant mice (*n* = 5). **(c)** IPGTT at 12 weeks of age (8 weeks after intraductal surgery) in the same mice as in **b**. (**d**) Area under the blood glucose curve by the trapezoidal method at 10 and 12 weeks of age time points. (**e**) On-target editing (A7), bystander editing (A2 and A12), and indel frequencies in bulk pancreas and in acinar/ductal-enriched (CD24-high) and endocrine-enriched (CD24-low) fractions from treated mutants at least 10 weeks after infusion. Points in b and c and bars in e show means ± s.e.m. Bars in d show the AUC of the group mean curve ± the standard error estimated by Prism.

To determine whether pancreatic ABE7.10-SpCas9 delivery improved glucose homeostasis, we performed intraperitoneal glucose tolerance tests (IPGTTs) six and eight weeks after treatment. At six weeks, sham-operated mutant mice exhibited markedly impaired glucose tolerance compared with wild-type controls, with blood glucose peaking at about 406 mg/dL at 15–30 min and remaining elevated at 197 mg/dL at 120 min (Fig. 3b). In contrast, ABE7.10-treated mutants showed substantially improved glucose clearance, with blood glucose declining to 127.4 mg/dL at 120 min, approaching wild-type levels of 95.6 mg/dL (Fig. 3b). At eight weeks, sham-operated mutants continued to exhibit impaired glucose tolerance, with blood glucose peaking at approximately 371 mg/dL at 30 min and remaining elevated at 284.8 mg/dL at 120 min (Fig. 3c).

In contrast, ABE7.10-treated mutants maintained improved glucose tolerance, with blood glucose reaching approximately 140.2 mg/dL at 120 min, approaching wild-type levels of 127 mg/dL (Fig. 3c). Quantification of the area under the glucose-time curve (AUC) revealed approximately 35% and 46% reductions in ABE7.10-treated mutants compared with sham-operated mutants at six and eight weeks, respectively with AUC values in treated mutants approaching wild-type levels (Fig. 3d).

To compare editing across pancreatic cell populations, we digested the mouse pancreata and isolated endocrine-enriched (CD24-low) and acinar/ductal-enriched (CD24-high) cell fractions by fluorescence-activated cell sorting (FACS). Notably, on-target editing at A7 reached approximately 21.6% in the endocrine-enriched fraction, compared with approximately 3.2% in the acinar/ductal fraction and 2.0% in bulk pancreas with <2% editing at neighboring adenines (Fig. 3e). The roughly seven-fold enrichment of correction in the endocrine-enriched compartment relative to the acinar/ductal fraction, together with the near-complete normalization of glucose tolerance, indicates that intraductal delivery reaches the cell population whose loss defines the diabetic phenotype of WS. Importantly, our data supports that correction of 21.6% of the pathogenic allele in the endocrine-enriched pancreatic fraction may be sufficient to achieve meaningful metabolic benefit in a loss-of-function preclinical model of WS.

## DISCUSSION

WS is an attractive target for gene correction because its diverse clinical manifestations across multiple organ systems arise from dysfunction of a single protein, WFS1, encoded by the *WFS1* gene^1,4^. Although pharmacological approaches targeting downstream cellular stress pathways have shown encouraging findings in early clinical studies^1^, they do not correct the underlying genetic cause. Here, we demonstrate that adenine base editing can correct a pathogenic *WFS1* variant in patient-derived neural cells and *in vivo*, with improvements in cellular stress responses and glucose metabolism.

Our findings provide several lines of evidence supporting the therapeutic potential of *WFS1* correction using ABE7.10. First, delivery of ABE7.10 ribonucleoprotein using eVLPs^38,39^ corrected nearly 80% of target alleles in iPSC-derived NPCs which resulted in a 4.0-fold increase in *WFS1* cDNA correction, increased *WFS1* transcript and WFS1 protein levels, normalized caspase-3/7 activity, and reduced reactive oxygen species by 85%. These results demonstrate that genetic correction can improve cellular abnormalities associated with WFS1 dysfunction^8,40,41^. Importantly, because the second pathogenic frameshift allele remained uncorrected, these findings suggest that restoring one functional WFS1 allele may be sufficient to improve disease-associated cellular phenotypes. This is particularly relevant to recessive WS, where restoration of sufficient WFS1 function may be therapeutically meaningful without correction of both alleles. Although base editing increased WFS1 protein abundance and ameliorated disease-associated cellular phenotypes, further studies are needed to determine the extent of genetic correction required to achieve sustained functional recovery. Second, the efficient correction of the pathogenic allele in the brain achieved with ABE7.10 delivery further supports the therapeutic potential of correcting endogenous *Wfs1 in vivo*. Delivery of a split intein ABE in neonatal mice using dual AAV vectors^28^ corrected the corresponding W542* variant in multiple brain regions of *Wfs1* mice, including the cortex, cerebellum, hippocampus, and brainstem. Editing reached 47% in sorted cortical nuclei. Third, delivery of the same editor and guide RNA to the pancreas through retrograde intraductal infusion restored glucose tolerance to levels comparable to healthy controls. Together, these findings demonstrate that a shared base-editing strategy can correct the corresponding pathogenic *WFS1* variants in neural and pancreatic tissues and ameliorate disease-associated phenotypes in patient-derived neural cells and in the pancreas.

An important observation is that substantial metabolic improvement occurred despite incomplete editing of the target allele. This suggests that correction of every affected cell may not be necessary to achieve functional benefits. However, the relationship between editing efficiency and therapeutic response remains unclear and will require further investigation.

Our comparison of ABEs also highlights the importance of balancing editing efficiency and specificity^13,25^. Although ABE8e and ABE8e-V106W generally achieved higher editing efficiencies than ABE7.10, they produced substantially more bystander editing, including a p.M539V substitution of unknown clinical significance^30,33^. *In vivo*, ABE7.10 achieved on-target editing comparable to ABE8e-V106W across multiple brain regions while substantially reducing bystander editing. These findings suggest that maximizing editing efficiency alone may not be the optimal strategy, particularly when unintended substitutions occur within the coding sequence of the target gene.

Previous studies have demonstrated the feasibility of correcting *WFS1* variants in patient-derived induced pluripotent stem cells using adenine base editing^42^ or CRISPR-Cas9-mediated homology-directed repair^11^. Gene supplementation using intravitreal AAV delivery has also shown neuroprotective effects in *Wfs1* knockout mice^43^. Our study extends these findings by demonstrating direct correction of a pathogenic *WFS1* variant *in vivo*, with improved glucose tolerance after pancreatic delivery. Unlike gene supplementation, base editing restores the endogenous genetic sequence, potentially preserving physiological regulation of WFS1 expression^13^. The broader promise of our approach is supported by our registry analysis, which identified at least one potentially base-editable allele in approximately 68.5% of 231 genotyped patients. Although each variant will require independent optimization, these findings support the development of a broader platform for allele-specific correction of pathogenic *WFS1* variants.

Several limitations remain. The long-term durability and safety of editing remain to be established. Building on the efficient base editing achieved in the brain and the metabolic improvements observed in this study, future studies should determine whether base editing can restore neurological and visual function in adult mice with established disease manifestations. Another important direction is to investigate whether base editing can prevent or ameliorate sensorineural hearing loss, a common manifestation of Wolfram syndrome^44,45^. Assays of voluntary wheel running^46^, gait^47^, neuromuscular strength^48^, visual acuity^49^, and acoustic startle^50,51^ are well characterized in this model. Applying them to mice treated with CNS-directed ABE7.10 will determine whether editing of the brain translates into improvements in motor performance, gait, neuromuscular strength, visual acuity, and sensorimotor function, and such studies are a priority for future work.

In summary, our findings demonstrate that adenine base editing can correct a pathogenic *WFS1* variant in patient-derived neural cells and in multiple organs *in vivo*. The accompanying improvements in cellular stress responses and glucose tolerance suggest that precise correction of endogenous *WFS1* may provide a therapeutic approach to the multisystem manifestations of WS.

Importantly, these results establish a foundation for developing gene-correction therapies that address the underlying genetic cause of WS rather than individual downstream manifestations. More broadly, this work provides a framework for extending base-editing strategies to other monogenic forms of syndromic diabetes, in which precise correction of a base-editable pathogenic variant could provide benefits across multiple affected tissues. Further optimization of delivery, editing specificity, durability, and tissue targeting will be essential for translating this approach into clinical applications.

## RESOURCE AVAILABILITY

### Lead contact

Further information and requests for resources and reagents should be directed to and will be fulfilled by the lead contact, Fumihiko Urano.

### Materials availability

Plasmids generated in this study, the W540* HEK293T reporter line, and the humanized *Wfs1*^W542*^ mouse line are available from the lead contact on request under a completed materials transfer agreement.

### Data and code availability

Any additional information required to reanalyze the data reported in this paper is available from the lead contact on request.

## ACKNOWLEDGMENTS

This work was partly supported by the grants from the National Institutes of Health (NIH)/NIDDK (DK132090, DK020579) and philanthropic supports from the Auerbach Hyman Fund, Jerome W. Gratenstein Memorial Foundation, the WAV fund, the Silberman Fund, the Ellie White Foundation for the Rare Genetic Disorders, the Snow Foundation, the Unravel Wolfram Syndrome Fund, the Stowe Fund, the Feiock Fund, the Cachia Fund, the Gildenhorn Fund, the Eye Hope Foundation, the Philipp Fund, Ontario Wolfram League, Associazione Gentian Sindrome di Wolfram Italia, Alianza de Familias Afectadas por el Sindrome Wolfram Spain, Wolfram syndrome UK, and Association Syndrome de Wolfram France to F. Urano.

Research reported in this publication was also supported by the Washington University Institute of Clinical and Translational Sciences grant UL1TR002345 from the NIH/NCATS. The content is solely the responsibility of the authors and does not necessarily represent the official view of the NIH. C.L. acknowledges support from the National Science Foundation (NSF) Graduate Research Fellowship Program (GRFP). C.L. was supported by the NIH T32 Translational Research in Biomaterials Training Program (T32EB006359). S.B. acknowledges support from Hartwell Individual Biomedical Research Award (The Hartwell Foundation), Faculty Starter Grant in Translational Medicine (PhRMA Foundation) and Massachusetts Life Sciences Center. The authors thank the Hope Center Viral Vectors Core at Washington University School of Medicine, and Animal Behavior Core at Washington University School of Medicine, supported by the NICHD (P50 HD103525, IDDRC@WUSTL). We thank the individuals with Wolfram syndrome and their families who participate in the Washington University Wolfram Syndrome Research Clinic and International Registry and patient iPSC donors without whom this work would not be possible (https://wolframsyndrome.wustl.edu).

## AUTHOR CONTRIBUTIONS

Conceptualization: S.B. and F.U.; methodology: C.L., J.J.G.P., Z.A.L., S.E.M., and S.B.; investigation: J.J.G.P., C.L., Z.A.L., R.K., and H.N.P.; formal analysis: J.J.G.P., C.L., Z.A.L., and R.K.; software: C.L.; flow sorting: D.P.T., X.W.; imaging: Y.L.; behavioral phenotyping: S.E.M.; writing – original draft: J.J.G.P., C.L., Z.A.L., S.B., and F.U.; writing – review and editing: J.J.G.P., C.L., Z.A.L., S.B., and F.U.; visualization: J.J.G.P., C.L., and Z.A.L.; supervision: S.B. and F.U.; funding acquisition: S.B. and F.U.

## DECLARATION OF GENERATIVE AI AND AI-ASSISTED TECHNOLOGIES IN THE MANUSCRIPT PREPARATION PROCESS

During the preparation of this work, the authors used ChatGPT and Claude to improve the scientific tone of the manuscript. After using this tool, the authors reviewed and edited the content as needed and take full responsibility for the content of the published article.

## SUPPLEMENTAL INFORMATION

Document S1. Figures S1–S2 and Tables S1–S2.

---

**Extended Data Figure 1.**
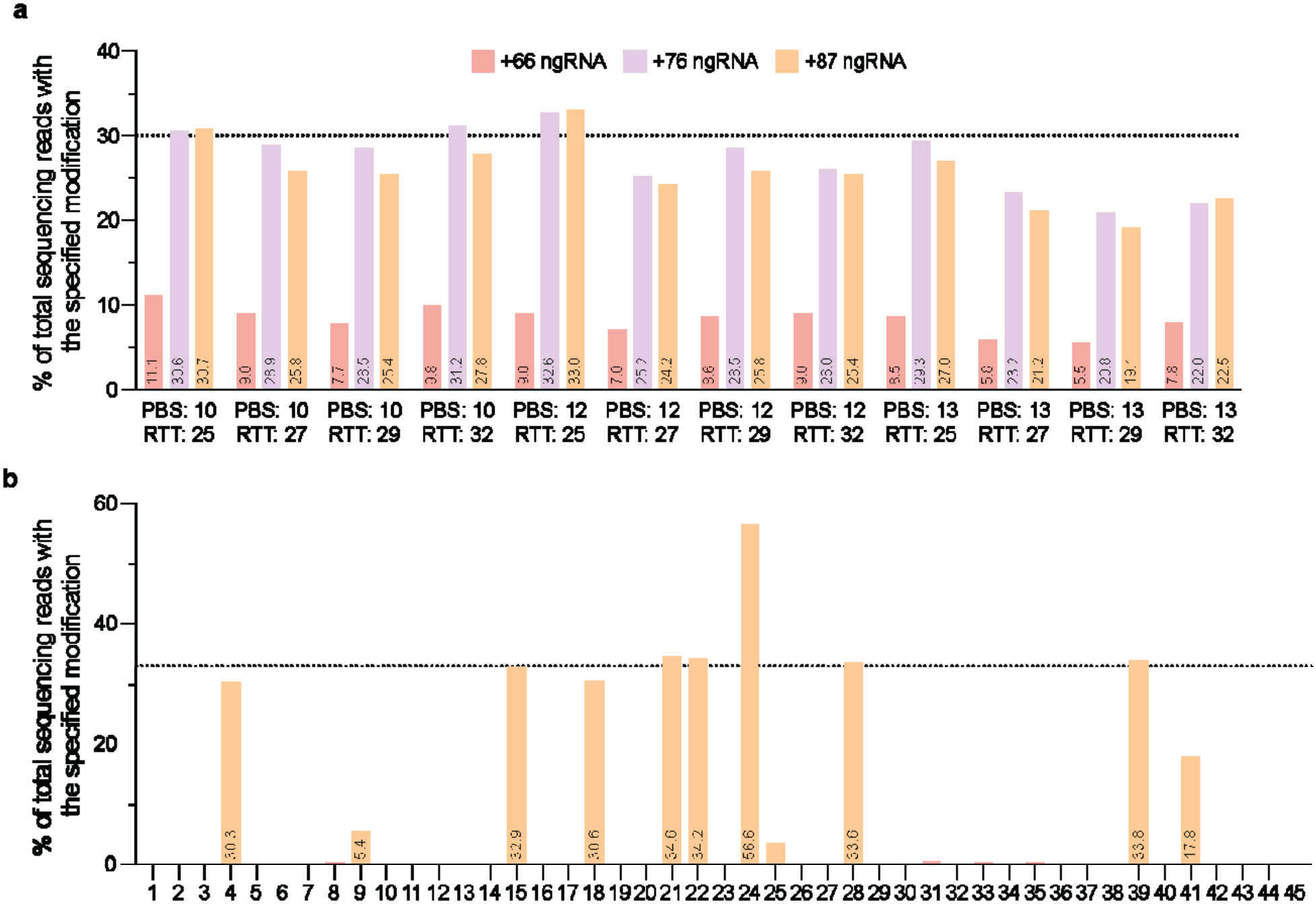
Prime editing to establish WFS1 c.1620G>A (p.W540*) model cell line. **(a)** Prime editing screen of pegRNAs to install the pathogenic target in HEK293T cells to generate WFS1 c.1620G>A (p.W540*) HEK293T line. Bars show percent G•C-to-A•T conversion at the target nucleotide for plasmid-transfected cells. Engineered prime editing sgRNA (epegRNA) were designed with prime binding site (PBS) lengths: 10, 12, and 13; reverse transcriptase template (RTT) length: 25, 27, 29, and 32; and nicking sgRNA (ngRNA) distance from the nick: +66, +76, and +87. **(b)** Screening of single cell clones to investigate level of c.1620G>A installation of pathogenic target. Prime editing was performed with epegRNA with PBS of 12, RTT of 25, and ngRNA at position +87.

**Extended Data Figure 2.**
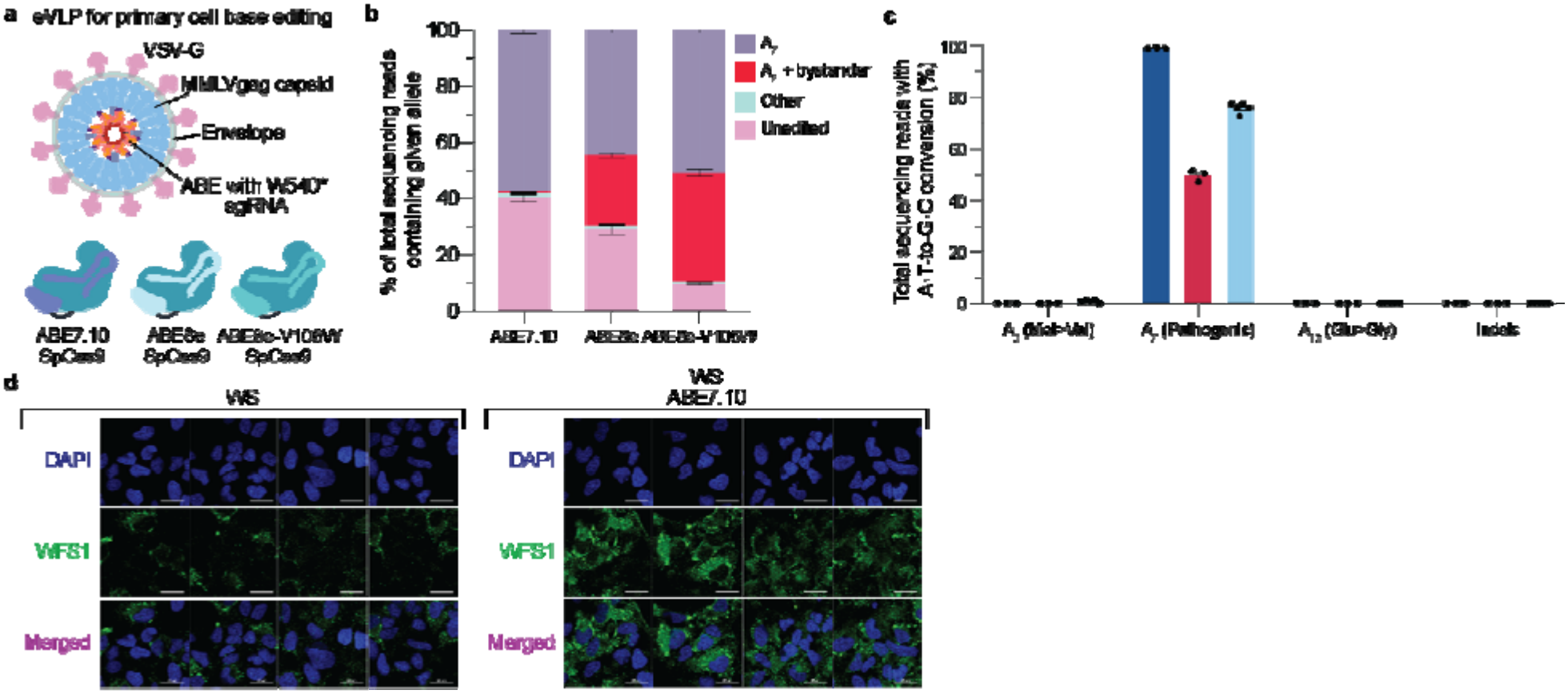
Base editing of patient-derived WS NPCs using eVLPs. **(a)** Schematic of the eVLPs used to deliver base editor ribonucleoprotein to primary cells, showing the VSV-G envelope, MMLV gag capsid, and the three SpCas9 base editor cargoes carried forward from the screen. **(b)** Allele-level composition of the same sequencing data, as the percentage of total reads carrying correction at A7 alone, correction at A7 together with a bystander edit, other edited alleles, or unedited. Error bars represent the s.e.m. of individual biological replicates. **(c)** Assessment of adenine base editing on genomic DNA from 1.2 × 10^6^ patient-derived WS NPCs treated with 5.0 × 10^10^ ABE7.10 eVLPs. Editing efficiency was measured 3 days after ABE-eVLP transduction. Dots represent individual biological replicates. **(d)** Panel of immunofluorescence images of WFS1 protein expression in patient-derived WS NPCs treated with ABE7.10. WFS1 was detected using primary antibody binding to N-terminus of WFS1 protein and fluorophore-conjugated secondary antibody to assess recovery of WFS1 protein expression. WFS1 protein is shown in green and nuclei stained with DAPI (blue). Representative images are shown; scale bars, 20 µm.

**Extended Data Figure 3.**
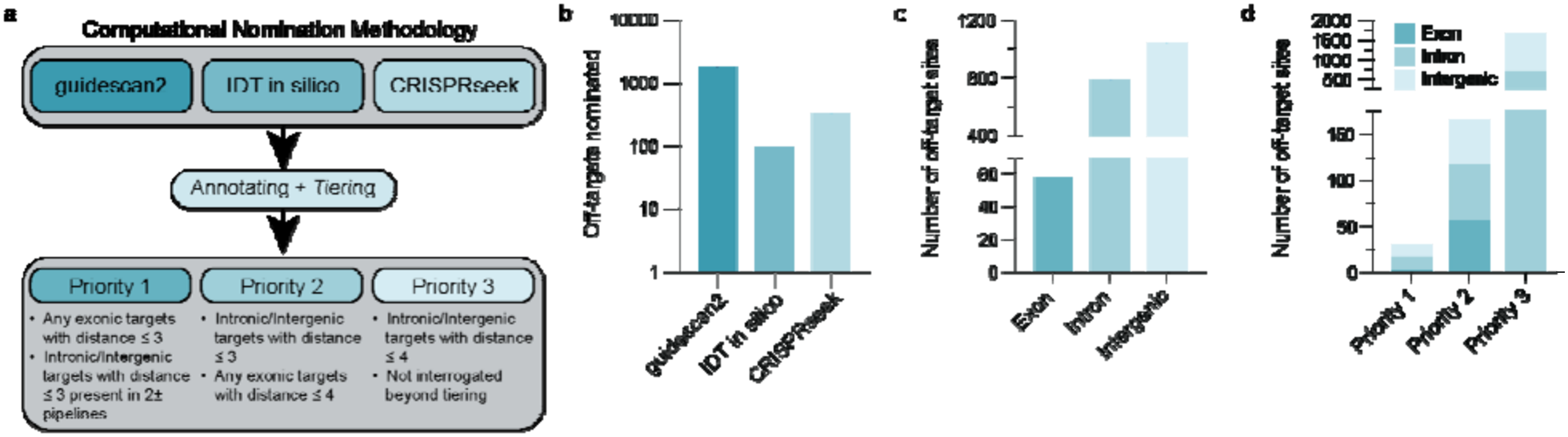
Computational off-target nomination workflow and determination of candidate off-target site list. **(a)** Overview of the pipeline used to nominate candidate off-target loci and assign them to priority classes based on impact/risk and likelihood of off-target editing. **(b)** Candidate off-target sites nominated from in silico platforms: guidescan2, IDT in silico, and CRISPRseek. **(c)** Nominated sites classified by genomic architecture: exon, intron, and intergenic. **(d)** Nominated sites assigned to priority classes outlined in the pipeline.

## EXPERIMENTAL METHODS

### Animals and ethics statement

All experimental protocols were reviewed, approved, and performed in accordance with the relevant guidelines and regulations of the Institutional Animal Care and Use Committee (IACUC) of Washington University in St. Louis and were in compliance with US National Research Council’s Guide for the Care and Use of Laboratory Animals, the US Public Health Service’s Policy on Humane Care and Use of Laboratory Animals, and Guide for the Care and Use of Laboratory Animals.

### Washington University Wolfram Syndrome and Related Disorders International Registry and Clinical Study classification

Genetic and clinical data were obtained from patients enrolled in the Washington University Wolfram Syndrome and Related Disorders International Registry and Clinical Study^52^. Genetic testing was performed in laboratories that were both CLIA-certified and CAP-accredited or that met equivalent regulatory and accreditation standards to identify pathogenic variants in *WFS1*. The study was conducted under approval from the Washington University Institutional Review Board (IRB protocol). Nonsense variants were classified as point-mutations that resulted in a premature stop codon; missense variants were classified as point-mutations that resulted in a different amino acid; and other variants were classified as frameshifts, insertions, deletions, and duplications. Presence of a single base transition point mutation on either allele of a patient was considered as having potential to be rescued by base editing. All 232 potential variants were identified from the mutant alleles of the 231 patients and classified as either an ABE or CBE target based on the presence of an A·T or C·G at the target base pair, respectively.

### Human participants and patient-derived cell lines

All work involving human iPSCs (hiPSCs) was conducted in accordance with the Embryonic Stem Cell Research Oversight (ESCRO) Committee at Washington University in St. Louis. The female wild-type control hiPSC line AN1.1 was obtained from the Genome Engineering and iPSC Center (GEiC) at Washington University in St. Louis, as previously described^53^. The female WS hiPSC line W15 was generated by the GEiC through Sendai virus-mediated reprogramming of skin fibroblasts from a previously characterized patient (WU.WOLF-15) carrying compound heterozygous *WFS1* variants c.1620G>A (p.W540*) and c.439delC (p.R147fs)^52^.

### Mammalian cell culture

HEK293T cells (ATCC, CRL-3216), Gesicle Producer 293T (Takara, 632617), were grown in Dulbecco’s Modified Eagle’s Medium (DMEM) (Thermo Fisher Scientific, 10313039) supplemented with GlutaMax (Thermo Fisher Scientific, 35050061) and 10% (v/v) fetal bovine serum (FBS), noted hereafter as DCM. Patient-derived iPSCs were cultured with mTeSR™ Plus (Stemcell Technologies, 100-0276) on Matrigel (Corning, 354277) coated, tissue culture treated, 6-well plates with daily media changes and passaged with ReleSR (Stemcell Technologies, 100-0484). Patient-derived NPCs were cultured in STEMdiff^TM^ Neural Progenitor Medium (Stemcell Technologies, 05833) on Matrigel (Corning, 354277) coated, tissue culture treated, 6-well plates with daily media changes and passaged with Accutase (Stemcell Technologies, 07920) with Y-27632 (Dihydrochloride) (Stemcell Technologies, 72307) if cell recovery and/or growth was impaired for the previous passage. All cells were cultured at 37°C with 5% carbon dioxide and were confirmed to be negative for mycoplasma.

### Neural progenitor cell differentiation

hiPSC lines AN1.1 (WT) and W15 (*WFS1* p.W540*/p.R147fs) were differentiated into neural progenitor cells (NPCs) using a dual-SMAD inhibition protocol. Briefly, hiPSCs were dissociated with Accutase (Stemcell Technologies, 07920) and aggregated into embryoid bodies (EBs) in Neurobasal-A medium (Thermo Fisher Scientific, 10888022) supplemented with B27 without vitamin A (Thermo Fisher Scientific, 12587010), non-essential amino acids (Thermo Fisher Scientific, 11140050), GlutaMax (Thermo Fisher Scientific, 35050061), 2-mercaptoethanol (Thermo Fisher Scientific, 21985023), penicillin-streptomycin (Thermo Fisher Scientific, 15140122), 100 nM LDN193189 (Stemcell Technologies, 72147), and 10 µM SB431542 (Stemcell Technologies, 72232). EBs were cultured for 4 days before being transferred to poly-L-ornithine/laminin-coated dishes. On day 12, neural rosettes were isolated using Neural Rosette Selection Reagent (Stemcell Technologies, 05832) and replated onto Matrigel/laminin-coated dishes. NPCs were subsequently expanded and maintained in STEMdiff^TM^ Neural Progenitor Medium (Stemcell Technologies, 05833).

### Molecular cloning

All plasmids were cloned by using kinase, ligase, DpnI (KLD) cloning, Gibson assembly, or Golden Gate assembly. Gene fragments and plasmid backbones were generated by PCR or restriction digestion, or purchased from Genscript or IDT. eVLP plasmids were cloned through Gibson assembly using pCMV-MMLVgag-3xNES-ABE8e plasmid as backbone (Addgene, #181751). Recombinant AAV (rAAV) vector plasmids were cloned through restriction enzyme digestion of Cbh_v5 AAV-ABE N-terminal (Addgene, 137177) followed by Gibson assembly with PCR-amplified inserts. PCR-amplification was done using either Phusion High-Fidelity DNA Polymerase (Thermo Fisher Scientific, F-530L) or Q5 High-Fidelity DNA Polymerase (New England Biolabs, M0491L). All plasmids used for mammalian tissue culture experiments were cultured and purified from 5-alpha (New England BioLabs, C2987H) or NEB Stable for rAAV plasmids (New England BioLabs, C3040H) using QIAprep Spin Miniprep kit (Qiagen, 27106), ZymoPURE II Midiprep kit (Zymo Research, D4201), or PureYield Plasmid Miniprep kit (Promega, A1222).

### Generation of monoclonal HEK293T

HEK293T cells were seeded in 96-well plates at a density of 20,000 cells per well in 100 µL of DCM 20–24 h before transfection. Cells were transfected with 333 ng of prime editor plasmid, 167 ng MLH1dn plasmid, 110 ng pegRNA, and 37 ng ngRNA following manufacturer’s recommendations for Lipofectamine 2000 (Thermo Fisher Scientific, 11668019) per well. At 72 h post-transfection, limiting dilution was performed to isolate a monoclonal cell population using 10× 96-well plates targeting 0.5 cells/well in 100 µL of culture media. Monoclonal cell populations were observed and picked for continued passaging and next-generation sequencing as described below was used to confirm genome editing levels.

### Plasmid transfections of p.W540* HEK293T cells

Monoclonal HEK293T cells carrying the WFS1 p.W540* variant was seeded in 96-well plates at a density of 20,000 cells per well in 100 µL of DCM 20–24 h before transfection. Cells were transfected with 250 ng of base editor plasmid and 83 ng of sgRNA plasmid using 0.5 µL of Lipofectamine 2000 (Thermo Fisher Scientific, 11668019) per well. At 48 h post-transfection, cells were washed with Dulbecco’s phosphate-buffered saline (DPBS) and lysed in 50 µL of lysis buffer containing 10 mM Tris-HCl (pH 8.0), 0.05% SDS, and 25 µg/mL Proteinase K (New England Biolabs, P8107S). Lysates were incubated at 37 °C for 1–2 h, followed by heat inactivation at 80 °C for 30 min.

### ABE-eVLP production and purification

ABE-eVLPs were produced as previously described^38,39^. Briefly, Gesicle Producer 293T cells were plated at a density of 5 × 10^5^ cells per mL in 10 mL of DCM in T75 flask. After 20–24 h, Gesicle cells were transfected with a mixture of plasmids totaling 9.3 µg using jetPRIME transfection reagent (Polyplus) following the manufacturer’s protocol. For production of v4 ABE-eVLPs, plasmids encoding VSV-G, MMLV Gag–Pol, MMLV Gag–3×NES–ABE variant, and sgRNA were combined at a mass ratio of 1:8.4:2.8:11.

At 42–48 h post-transfection, culture supernatants were collected and centrifuged at 1,000 × g for 5 min to remove cellular debris, followed by filtration through a 0.45-µm polyethersulfone (PES) or polyvinylidene difluoride (PVDF) membrane. For eVLPs intended for immortalized cell lines, filtered supernatants were mixed with 4× Lentivirus Concentration Solution^54^ and incubated overnight at 4 °C. The following day, eVLPs were pelleted by centrifugation at 1,500 × g for 30 min at 4 °C and concentrated 100-fold by resuspension in Opti-MEM (Thermo Fisher Scientific, 31985062). For eVLPs intended for primary cells, particles were concentrated using a 20% (w/v) sucrose cushion prepared in DPBS. For long-term storage, eVLPs were aliquoted and stored at −80°C until use.

### ABE-eVLP transduction in cell culture and genomic DNA isolation

Target cells were plated for transduction in 96-well plates at a density of 10,000–20,000 cells per well in 100 µL of culture medium depending on cell type. After 20–24 h, ABE-eVLPs were added directly to the culture media in each well. After 48–72 h, crude cellular genomic DNA lysate was isolated by addition of lysis buffer (10 mM Tris-HCl pH 8.0, 0.05% SDS, and 25 µg/mL Proteinase K (New England Biolabs, P8107S)) at 37°C for 1–2 h followed by heat inactivation at 80°C for 30 min.

### AAV production

The AAV vectors were prepared at the Hope Center Viral Vectors Core at Washington University School of Medicine. Briefly, HEK293T packaging cell line were maintained in DMEM (Thermo Fisher Scientific, 10313039) supplemented with 5% FBS, 100 units/ml penicillin, 100 mg/ml streptomycin at 37°C with 5% CO_2_. Cells were seeded in CellSTACK culture chambers (Corning, 3313) at 30–40% confluence approximately 24 h before transfection, reaching 70–80% confluence at the time of transfection. Cells were transfected with a total of 960 µg plasmid DNA, comprising 286 µg capsid plasmid, 448 µg pHelper plasmid, and 226 µg AAV transfer plasmid, using polyethylenimine (PEI)-based transfection protocol with modifications^55^. At 72 h post-transfection, cells were harvested and lysed by three freeze–thaw cycles. Cell lysates were treated with 25 U/mL Benzonase® Nuclease HC (Sigma-Aldrich, 71205-M) at 37 °C for 30 min, followed by purification using iodixanol density-gradient centrifugation. Purified vectors were washed three times with PBS containing 5% sorbitol and concentrated using Vivaspin 20 centrifugal concentrators with a 100-kDa molecular weight cutoff (Sartorius, VS2042). Vector genome titers were determined by qPCR using primers and a labeled probe targeting the AAV inverted terminal repeat (ITR) sequence^56^ (Supplemental Table 2).

### WFS1 mouse model

The *Wfs1* W542* knock-in mouse model was generated on a 129Sv/Ev genetic background using CRISPR–Cas9-mediated homology-directed repair, as previously described^26^. Briefly, CRISPR–Cas9 ribonucleoprotein complexes and a single-stranded DNA donor template were introduced into 129Sv/Ev zygotes to install the *Wfs1* c.1626G>A (p.Trp542Ter; W542*) variant (NM_011716.2). This substitution converts the wild-type TGG codon to a premature TGA stop codon in exon 8, corresponding to the human *WFS1* c.1620G>A (p.Trp540Ter; W540*) variant. Additional nucleotide substitutions were introduced into the surrounding target sequence to enable recognition of the human and mouse alleles by the same guide RNA (Fig. 1b). Founder mice were backcrossed to 129Sv/Ev mice and maintained on a congenic 129Sv/Ev background. Homozygous *Wfs1* W542* mice and wild-type littermates were used for subsequent experiments. All animal procedures were approved by the IACUC at Washington University School of Medicine in St. Louis. Mice were housed under controlled environmental conditions with a 12 h light/dark cycle and ad libitum access to food and water. Animals were monitored regularly for health and welfare. Male mice were randomly assigned to experimental groups, and investigators were blinded to treatment allocation during outcome assessment. Sample sizes for individual experiments are reported in the corresponding figure legends.

### *In vivo* delivery

#### Intracerebroventricular injection

Neonatal intracerebroventricular (ICV) injections were performed as previously described^28,57^. Briefly, AAV aliquots were thawed on ice and diluted to the desired concentration in sterile phosphate-buffered saline (PBS). P0 mice were cryo-anaesthetized. Following disinfection with 70% ethanol, the injection site was identified approximately 1 mm lateral to the sagittal suture, midway between bregma and lambda. Using a 10-µL Hamilton syringe fitted with a 32-gauge needle, the needle was inserted perpendicular to the skull to a depth of approximately 2 mm. A total of 2 µL of viral suspension was administered per hemisphere over approximately 6 s, followed by a 10 s pause before needle withdrawal to minimize reflux. The procedure was repeated in the contralateral hemisphere for a total injection volume of 4 µL per animal. For dual AAV delivery, each animal received 5.0 × 10^10^ vg of each AAV-PHP.eB construct, corresponding to a total dose of 1.0 × 10^11^ vg per mouse. Following injection, pups were placed on a 37 °C warming pad until normal coloration and spontaneous movement returned. Pups were returned to their dam after recovery.

### Intraductal pancreatic delivery of viral vectors

Pancreatic intraductal delivery of AAVvectors was performed in 4-week-old mice using a modified version of the procedure described^58^. Briefly, mice were anesthetized with isoflurane (4.0% for induction and 1.5–2.0% for maintenance) and placed in the supine position on a temperature-controlled surgical platform under a dissecting microscope. Following abdominal hair removal and preparation of the surgical field with povidone-iodine and 70% ethanol, a midline laparotomy was performed to expose the duodenum and the common biliary-pancreatic duct. The duodenum was gently mobilized using sterile, saline-moistened cotton applicators to visualize the ampulla of Vater and the common bile duct. A curved microvascular clamp (World Precision Instruments, 14119) was placed on the common bile duct proximal to the pancreatic duct junction to prevent retrograde delivery of the infusate into the liver.

A small puncture was created in the duodenal wall opposite the ampulla of Vater using a 30-gauge needle. A flexible 31-gauge fused-silica cannula (MicroFil, World Precision Instruments, CMF31G; 100 µm inner diameter, 238 µm outer diameter), connected to a 1-mL Luer-lock syringe mounted on a programmable single-syringe infusion pump (New Era Pump Systems, NE-1000), was introduced through the duodenal puncture, advanced through the sphincter of Oddi, and positioned within the common biliary-pancreatic duct near the pancreatic duct junction. A second microvascular clamp was positioned at the ampulla to secure the cannula and prevent reflux into the duodenum. Viral solutions were prepared in sterile PBS containing 4% (w/v) polyethylene glycol 8000 (PEG 8000; [manufacturer, catalog number]) and infused at a controlled rate of 75 µL/min. For dual-AAV delivery, each animal received 5.0 × 10¹ vg of each AAV-KP1 construct, corresponding to a total dose of 1.0 × 10¹¹ vg per pancreas in an infusion volume of approximately 150 µL delivered over approximately 2 min. Throughout the infusion, exposed abdominal tissues were kept moist with sterile saline.

Following infusion, the cannula and microvascular clamps were carefully removed, and the abdominal contents were returned to their anatomical positions. The abdominal wall was closed using continuous 4-0 Vicryl sutures (Ethicon, J304), followed by interrupted 4-0 polypropylene sutures (Ethicon, S8683GX) to close the skin. Postoperative analgesia included subcutaneous administration of meloxicam (5 mg/kg). Animals were maintained on a warming pad until recovery from anesthesia and monitored closely for seven days after surgery. All surgical procedures were performed under aseptic conditions in accordance with IACUC guidelines.

### Nuclear isolation and sorting

Nuclei isolation was performed as previously described^38,57^. Briefly, collected brain hemispheres were transferred to the Dounce homogenizer (Sigma-Aldrich, D8938) along with 2 mL of EZ-PREP buffer (Sigma-Aldrich, NUC-101). Tissues were homogenized with 20 strokes with pestle A and 20 strokes with pestle B. The homogenates were combined with 1 mL of fresh EZ-PREP buffer and were centrifuged at 500 x g for 5 min at 4°C. Supernatant was decanted and the nuclei pellet was washed by resuspending in 3 mL of ice-cold Nuclei Suspension Buffer (80 μg/ml BSA and 2.50 μM Vybrant DyeCycle Ruby (Thermo Fisher, V10309) in DPBS). The mixture was centrifuged again at 500 x g for 5 min at 4°C. The pellet was resuspended in 1 mL of Nuclei Suspension Buffer and was filtered through 35-μm cell strainer. The isolated nuclei were flow-sorted using the BD FACSAria II or Beckman Coulter MoFlo Astrios Cell Sorter at the Boston University flow cytometry core. See Supplemental Fig. 1 for a representative example of fluorescence-activated nuclei sorting gating. For capsid screening and gene editing readout, %EGFP–KASH^+^ was analyzed in FlowJo. Nuclei were sorted into DNAdvance lysis buffer (Beckman Coulter, A48705) supplemented with 25 mM dithiothreitol and 1.4 µg/mL Proteinase K. The genomic DNA was subsequently purified following the manufacturer’s protocol using DNAdvance kit (Beckman Coulter, A48705).

### Whole pancreas single cell preparation

Primary pancreatic islets were isolated from mice using a modified collagenase-based isolation protocol as previously described^59,60^. Briefly, mice were euthanized according to IACUC guidelines, and the abdominal cavity was exposed to identify the common bile duct. The pancreas was perfused and digested as described above. Following digestion, the pancreatic tissue suspensions were washed twice with HBSS supplemented with 1% (w/v) bovine serum albumin (BSA), with centrifugation at 300 *x g* for 5 min between washes to remove residual collagenase. The cell pellets were subsequently resuspended in 10 mL of TrypLE Express (Thermo Fisher Scientific, 12604013) and incubated in a 37°C water bath for 5-10 min depending on dissociation. Following incubation, the suspensions were vigorously agitated to facilitate further dissociation into single cells. The resulting cell suspensions were passed through prewetted 100-µm cell strainers to remove undigested tissue fragments and cellular aggregates.

### Pancreatic single-cell fluorescence-activated cell sorting

Single-cell suspensions prepared from whole pancreata were resuspended in FACS buffer (DPBS containing 2% [v/v] FBS and 2 mM EDTA) and stained for 30 min at 4 °C with Brilliant Violet 510 anti-mouse CD45 (clone 30-F11, BioLegend 103138; 1:200), APC anti-mouse CD31 (clone 390, BioLegend 102409; 1:200), PE anti-mouse EpCAM (clone G8.8, Invitrogen 12-5791-82; 1:200), and FITC anti-mouse CD24 (clone M1/69, BioLegend 101805; 1:200), together with eBioscience Fixable Viability Dye eFluor 780 (Invitrogen 65-0865-14; 1:1,000). Stained cells were washed and resuspended in RPMI 1640 (Thermo Fisher Scientific, 11875093) supplemented with 10% (v/v) FBS and 1% (v/v) penicillin–streptomycin (Thermo Fisher Scientific, 15140122).

Cells were sorted using a BD FACSAria cell sorter II, and data were acquired and analyzed using FACSDiva software (version 9.0.1). Cellular debris and doublets were excluded based on forward- and side-scatter characteristics, followed by exclusion of viability dye-positive nonviable cells, CD45-positive hematopoietic cells, and CD31-positive endothelial cells. The remaining EpCAM-positive epithelial cells were separated according to CD24 expression into endocrine-enriched (CD24-low) and acinar/ductal-enriched (CD24-high) fractions. Sorted cells were collected into complete RPMI 1640 and processed immediately for genomic DNA isolation and amplicon sequencing. The gating strategy and representative sorting profiles are shown in Supplemental Fig. 2.

### Sequencing and molecular analysis

#### High-throughput sequencing of genomic DNA samples and data analysis

Amplicon libraries for high-throughput sequencing were prepared by two rounds of PCR using Phusion High-Fidelity DNA Polymerase (Thermo Fisher Scientific, F-530L) or Q5 High-Fidelity DNA Polymerase (New England Biolabs, M0491L). In the first PCR (PCR1), genomic regions of interest were amplified from 1–5 µL of cell or tissue lysate using locus-specific primers containing Illumina adapter overhangs provided in Supplemental Table 1. PCR1 conditions were as follows: initial denaturation at 98 °C for 2 min 30 s; 28–33 cycles of 95 °C for 15 s, 61–72 °C for 30 s, and 72 °C for 30 s; followed by a final extension at 72 °C for 1 min. Annealing temperatures were optimized for each primer pair.

A second PCR (PCR2) was performed to incorporate unique Illumina sequencing indices using 1–3 µL of PCR1 product. PCR2 conditions were as follows: initial denaturation at 98 °C for 2 min 30 s; 7–12 cycles of 98 °C for 15 s, 61°C for 20 s, and 72 °C for 30 s; followed by a final extension at 72 °C for 1 min. Following PCR2, libraries were pooled and purified by electrophoresis on a 2% agarose gel using the QIAquick Gel Extraction kit (Qiagen, 28706).

Library fragment sizes were assessed using an Agilent TapeStation with D1000 ScreenTape (Agilent, 5067-5582) and reagents (Agilent, 5067-5583), and DNA concentrations were determined using the Qubit dsDNA High Sensitivity Assay kit (Thermo Fisher Scientific, Q33230). Libraries were sequenced on an Illumina MiSeq platform using the MiSeq Reagent kit v2 (300 cycles) (Illumina, MS-102-2002) or on a MiSeq i100 platform using 5M or 25M reagent kits (300 cycles) (Illumina, 20126565 or 20126568). Sequencing reads were demultiplexed using the MiSeq Reporter software (Illumina). Data analysis was conducted using CRISPResso2^61^.

Alignment of fastq files and quantification of editing frequency was performed by CRISPResso2 in batch mode where reads were filtered by minimum average quality score, the quantification window was set to encompass at least twenty nucleotides upstream and downstream of the sgRNA nick site, and ‘discard_indel_reads’ on. For representative plots, -- max_rows_alleles_around_cut_to_plot-- was set to 1000 and -- min_frequency_alleles_around_cut_to_plot—was set to 0.001.

### RT-qPCR

iPSC-derived NPCs were seeded at a density of 1.25 × 10^5^ cells per cm^2^ in 12-well plates. After 48 h, NPCs were subjected to a 10 mM dithiothreitol treatment for 30 min followed by a media swap. After 8 h of recovery, total RNA was extracted using TRIzol™ Reagent (Thermo Fisher Scientific, 15596018) and then purified using Direct-zol RNA Miniprep (Zymo Research, R2052) according to the manufacturer’s instructions and quantified by NanoDrop. RNA was reverse-transcribed with Maxima H Minus Reverse Transcriptase (Thermo Fisher Scientific, EP0753) using oligo(dT)_18_ and random hexamer mix with Invitrogen™ SUPERase·In™ RNase Inhibitor (Thermo Fisher Scientific, AM2694). Quantitative PCR was performed on a Quantstudio 7 Flex using SsoAdvanced Universal SYBR® Green Supermix (Biorad, 1725272) in 10 µL reactions run in triplicates. Primers for *WFS1* span the exon 7-8 exon-exon junction upstream of the premature termination codon. Expression was normalized to GUSB using the ΔΔCt method. Data are expressed as FC relative to the mutant mean. RT-qPCR primers are provided in Supplemental Table 2.

### Computational off-target analysis

Potential genomic off-target sites for the W540* sgRNA were identified using three computational prediction tools: CRISPRseek^36^, the Integrated DNA Technologies (IDT) CRISPR-Cas9 guide RNA design checker^35^, and GuideScan2^34^. CRISPRseek was run locally through R and both GuideScan2 and IDT CRISPR-Cas9 guide RNA design were run through their respective websites (access date: June 15, 2025). Candidate sites were consolidated based on genomic coordinates, strand orientation, and target sequence and annotated using the UCSC Genome Browser hg38 reference genome to determine their genomic locations, including exonic, intronic, and intergenic regions. The candidate off-target sites were then prioritized into three different priority classes for further analysis based on genomic location, the number of mismatches to the target sgRNA, and overlap between prediction tools.

Priority 1 sites included exonic coding targets with ≤ 3 mismatches and intronic or intergenic targets with ≤ 3 mismatches identified by at least two prediction pipelines. Priority 2 sites included the remaining intronic or intergenic targets with ≤ 3 mismatches and any exonic targets with ≤ 4 mismatches. Priority 3 sites comprised the remaining intronic and intergenic targets with ≤ 4 and other nominated sites not meeting the criteria for priorities 1 or 2.

All priority 1 sites were selected for experimental assessment in iPSC-derived NPCs. Cells were treated with either 2.5 × 10^8^ ABE7.10-SpCas9 or ABE8e-V106W-SpCas9 eVLP particles carrying the selected W540* SpCas9 sgRNA for 48 h. eVLP particle concentrations were quantified using a NanoFCM nanoparticle flow cytometry analyzer. Genomic DNA was subsequently collected, and the nominated off-target loci were amplified and analyzed by high-throughput sequencing as described above using primers reported in Supplemental Table 1.

### Cellular assays

#### Caspase-3/7 activity and cell viability assay

iPSC-derived NPCs were evaluated under three experimental conditions: wild-type control (AN1.1), unedited patient-derived WS NPCs (W15; *WFS1* p.W540*/R147fs), and W15 NPCs treated with ABE7.10-SpCas9 eVLPs. Cells were seeded at a density of 2 × 10^4^ cells per well in white-walled, clear-bottom 96-well plates. After 48 h, Caspase-3/7 activity and cell viability were measured using the ApoTox-Glo Triplex Assay (Promega, G6320) according to the manufacturer’s instructions. Briefly, 20 μL of viability reagent containing GF-AFC viability substrate (1:200 dilution in assay buffer) was added to each well and incubated for 30 min at 37°C. Fluorescence was measured using a BioTek Synergy H1 microplate reader at 400 nm excitation and 505 nm emission wavelengths. Subsequently, 100 μL of Caspase-Glo 3/7 reagent was added to each well and incubated for 30 min at 37°C before luminescence was measured.

Caspase-3/7 activity was normalized to cell viability by dividing the luminescence signal by the fluorescence signal for each well. Ratios were further normalized to the mean of untreated patient-derived WS NPCs within each experimental batch.

### Reactive oxygen species assay

Intracellular reactive oxygen species (ROS) levels were assessed in iPSC-derived NPCs under three conditions: wild-type control (AN1.1), unedited patient-derived WS NPCs (W15; *WFS1* p.W540*/R147fs), and W15 NPCs treated with ABE7.10-SpCas9 eVLPs. NPCs were seeded at 2 × 10^4^ cells per well in white-walled, clear-bottom 96-well plates. After 48 h, intracellular ROS levels were assessed using 5-(and-6)-chloromethyl-2′,7′-dichlorodihydrofluorescein diacetate, acetyl ester (CM-H2DCFDA) (Thermo Fisher Scientific, C6827), while cell viability was simultaneously assessed using the GF-AFC substrate from the ApoTox-Glo Triplex Assay (Promega, G6320). Briefly, a 5 mM CM-H2DCFDA stock solution was prepared in DMSO and diluted in STEMdiff^TM^ Neural Progenitor Medium (Stemcell Technologies, 05833) to a final concentration of 5 μM. Culture medium was replaced with fresh medium containing 5 μM CM-H2DCFDA and GF-AFC viability substrate (1:200 dilution in assay buffer), followed by incubation for 30 min at 37 °C. Fluorescence was measured using a BioTek Synergy H1 microplate reader at excitation and emission wavelengths of 485 and 535 nm, respectively, for CM-H2DCFDA, and 400 and 505 nm, respectively, for GF-AFC. ROS-associated fluorescence was normalized to cell viability by dividing CM-H2DCFDA fluorescence by GF-AFC fluorescence for each well. The resulting ratios were further normalized to the mean of untreated patient-derived WS NPCs within each experimental batch.

### WFS1 immunofluorescence staining

iPSC-derived NPCs were plated at a density of 6.25 × 10^4^ cells per cm^2^ in sterile 8 well chamber slides with #1.5H glass bottom (Ibidi, 80827). After 24 h, the media was aspirated and refreshed with 150 µL and then directly fixed with 150 µL of freshly prepared 4% paraformaldehyde (PFA) in DPBS for 10 min at 37°C followed by 10 min at room temperature.

Cells were washed with PBS and permeabilized with 1% Triton X-100 in DPBS for 10 min at room temperature. After washing, cells were blocked with 10% goat serum (Thermo Fisher Scientific, 16210064) in DPBS for 1 h at room temperature. Cells were then incubated overnight at 4°C with anti-WFS1 primary antibody (Proteintech, 26995-1-AP) diluted 1:500 in 5% goat serum in DPBS. Following primary antibody incubation, cells were washed and incubated for 1 h at room temperature with Alexa Fluor 488-conjugated goat anti-rabbit IgG secondary antibody (Thermo Fisher Scientific, A-11008) diluted 1:500 in 5% goat serum in DPBS. Cells were then counterstained with 0.5 µg/mL DAPI for 10 min at room temperature. Fluorescence images were acquired using a Nikon CSU-W1 SoRa spinning-disk confocal microscope equipped with 60x water immersion objective with 2.8x optical zoom.

WFS1 immunofluorescence intensity was quantified using Fiji (ImageJ) from 4–5 fields of view per biological replicate, with identical image acquisition and analysis settings applied across experimental conditions. The maximum Brenner gradient score z-plane section was selected on the DAPI channel and applied to all channels to compute mean WFS1 and DAPI fluorescence intensity with background subtraction.

### Metabolic phenotyping Intraperitoneal glucose tolerance test

IPGTTs were performed at 6 and 8 weeks after intraductal AAV administration and surgery, corresponding to 10 and 12 weeks of age, respectively. Three experimental groups were evaluated: sham-operated wild-type mice, sham-operated *Wfs1* W542* homozygous mice, and homozygous *Wfs1* W542* mice treated with intraductal dual AAV vectors (n = 5 sham-operated wild-type, 4 sham-operated mutant, and 5 treated mutant mice). The same animals underwent testing at both 10 and 12 weeks time points.

Mice were fasted for 6 h with ad libitum access to water before testing. Following determination of baseline blood glucose levels (0 min), D-glucose was administered intraperitoneally at a dose of 2 g/kg body weight, dissolved in sterile PBS, with the injection volume adjusted according to individual body weight. Blood glucose levels were measured from tail-vein blood using a handheld glucometer at 0, 15, 30, 45, 60, 90, and 120 min after glucose administration. Glucose tolerance was quantified by calculating the area under the glucose concentration–time curve using the trapezoidal method in Prism.

### Quantification and statistical analysis

Data are presented as mean and s.e.m. The sample size and the statistical tests used for each experiment are described in the figure legends. Statistical analysis was performed using GraphPad Prism software. For the GraphPad Prism comparisons shown, ns, *p* > 0.05; \**p* ≤ 0.05; \*\**p* ≤ 0.01; \*\*\**p* ≤ 0.001; \*\*\*\**p* ≤ 0.0001. The animal or independently plated cultures were the unit of replication throughout. Units, puncta, ROIs, and events were averaged within an animal or culture before statistical comparison. Exact *n* values for every panel are given in the figure.

## STAR METHODS

### KEY RESOURCES TABLE

#### Antibodies

Brilliant Violet 510 anti-mouse CD45 (clone 30-F11, BioLegend 103138, RRID:AB_2563061, 1:200); APC anti-mouse CD31 (clone 390, BioLegend 102409, RRID:AB_312904, 1:200); PE anti-mouse CD326/EpCAM (clone G8.8, Invitrogen 12-5791-82, 1:200); FITC anti-mouse CD24 (clone M1/69, BioLegend 101805, RRID:AB_312838, 1:200); eBioscience Fixable Viability Dye eFluor 780 (Invitrogen 65-0865-14, 1:1,000); WFS1 polyclonal antibody rabbit IgG (Proteintech 26995-1-AP, AB_2880717, 1:500); Alexa Fluor™ 488 goat anti-rabbit IgG (Thermo Fisher Scientific, A11034, AB_143165, 1:500).

### Bacterial strains

NEB 5-alpha (New England BioLabs C2987H); NEB Stable (New England BioLabs C3040H).

### Chemicals, peptides and recombinant proteins

Collagenase type V (Sigma-Aldrich C9263); TRIzol (Thermo Fisher 15596018); CM-H2DCFDA (Invitrogen C6827); Vybrant DyeCycle Ruby (Thermo Fisher V10309); Y-27632 dihydrochloride (STEMCELL); Accutase (STEMCELL); ReLeSR (STEMCELL 100-0484); Matrigel (Corning 354277); TrypLE Express (Gibco 12604013); Lipofectamine 2000 (Thermo Fisher); jetPRIME (Polyplus); Phusion and Q5 polymerases; Proteinase K (NEB); D-glucose [manufacturer, catalog number]; DAPI (4’,6-Diamidino-2-Phenylindole, Dilactate) (Biolegend 422801); meloxicam; isoflurane; 4% paraformaldehyde.

### Critical commercial assays

ApoTox-Glo Triplex Assay (Promega G6320); SsoAdvanced Universal SYBR Green Supermix (Bio-Rad 1725272); Maxima H Minus Reverse Transcriptase (Thermo Fisher EP0753); SUPERase-In (Thermo Fisher AM2694); Direct-zol RNA Miniprep (Zymo R2052); DNAdvance (Beckman Coulter A48705); QIAquick Gel Extraction (Qiagen); Qubit dsDNA HS (Thermo Fisher); MiSeq 300 v2 and MiSeq i100 5M/25M reagent kits (Illumina); QIAprep Spin Miniprep (Qiagen); ZymoPURE II Midiprep (Zymo); PureYield Plasmid Miniprep (Promega).

### Deposited data

Amplicon sequencing data [SRA BioProject accession — to be created].

### Experimental models: cell lines

HEK293T (ATCC CRL-3216); Gesicle Producer 293T (Takara 632617); W540* HEK293T line (this study); wild-type iPSC line AN1.1 [provenance and RRID]; patient iPSC line W15, *WFS1* p.W540*/p.R147fs [provenance, consent and RRID]; iPSC-derived NPCs from each; primary mouse embryonic fibroblasts (this study).

### Experimental models: organisms/strains

Mouse: humanized *Wfs1*^W542*^ knock-in on 129Sv/Ev, homozygous (this study) [RRID required by Cell for genetically modified organisms]; 129Sv/Ev wild-type controls [source].

### Oligonucleotides

All sgRNA spacer sequences; amplicon PCR1 and PCR2 primers for the on-target locus and for OT1–OT29; *WFS1* exon 7–8 and *GUSB* RT-qPCR primers; AAV ITR titering primers and probe. [Compile as Table S1 and cross-reference.]

### Recombinant DNA

sgRNA expression plasmids; ABE7.10, ABE8e, and ABE8e-V106W constructs paired with SpCas9, SpCas9-NG, SaCas9-KKH, and SauriCas9; eVLP plasmids VSV-G, MMLV gag-pol, MMLV gag-3xNES-ABE7.10-SpCas9, MMLV gag-3xNES-ABE8e-SpCas9, and MMLV gag-3xNES-ABE8e-V106W-SpCas9; split intein N-terminal and C-terminal ABE7.10-SpCas9 and ABE8e-V106W-SpCas9 AAV vector plasmids; EGFP-KASH AAV vector plasmid; AAV-PHP.eB, AAV-DJ, PM-AAV9, and AAV-KP1 capsid plasmids; pHelper.

### Software and algorithms

CRISPResso2^61^; GuideScan2^34^; IDT CRISPR-Cas9 guide RNA design checker^35^; CRISPRseek^36^; MiSeq Reporter (Illumina); GraphPad Prism ver.10.3.1; ZEISS ZEN; BD FACSDiva 9.0.1; off-target prioritization pipeline (this study).

### Other

Synergy H1 microplate reader (BioTek); QuantStudio 7 Flex; BD FACSAria; MoFlo Astrios (Beckman Coulter); ZEISS Axioscan 7; TapeStation D1000 (Agilent); Dounce homogenizer (Sigma-Aldrich D8938); EZ-PREP buffer (Sigma-Aldrich NUC-101); curved microvascular clamp (WPI 14119); 31-gauge blunt cannula; syringe pump (New Era [model]); handheld electric injector; glucometer; 4-0 Vicryl (Ethicon J304); 4-0 polypropylene (Ethicon S8683GX).

