## Supplemental Information for "Base editing rescues neural and diabetic phenotypes in preclinical models of Wolfram syndrome"

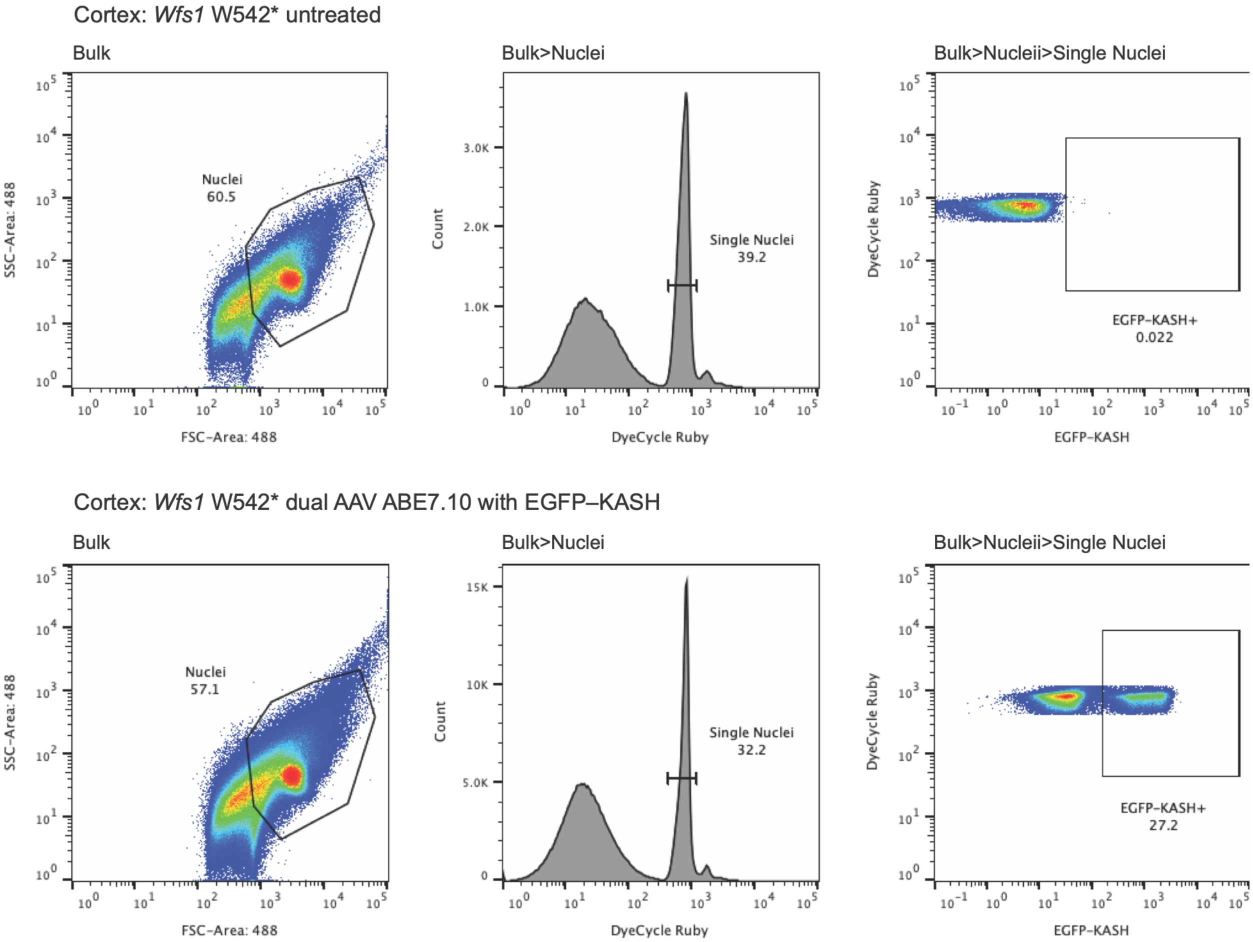


**Supplemental Fig. 1 | Flow cytometry plot for cortex nuclei sorting.**

Representative plots generated in FlowJo™ 10 show >150,000 events. Nuclei were sequentially gated based on FSC-Area/SSC-Area ratio, DyeCycle Ruby signal, and EGFP–KASH/DyeCycle Ruby ratio, as shown above. The first row demonstrates the gating strategy on a GFP-negative, *Wfs1* W542* untreated sample. The second row demonstrates the gating strategy on a GFP-positive, *Wfs1* W542* dual AAV-PHP.eB ABE7.10 with EGFP–KASH treated sample. EGFP–$KASH^+$ nuclei correspond to events that pass all three gates. This sorting strategy was used for all cortex, hippocampal, brainstem, and cerebellum nuclei sorting experiments.

**a**

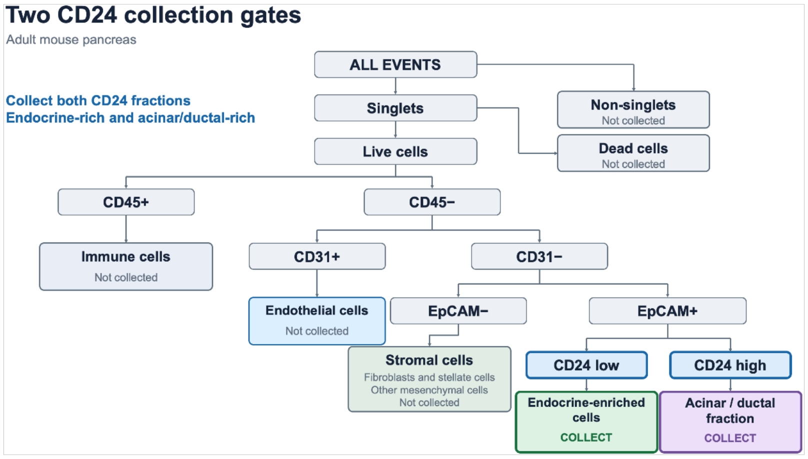


**b**

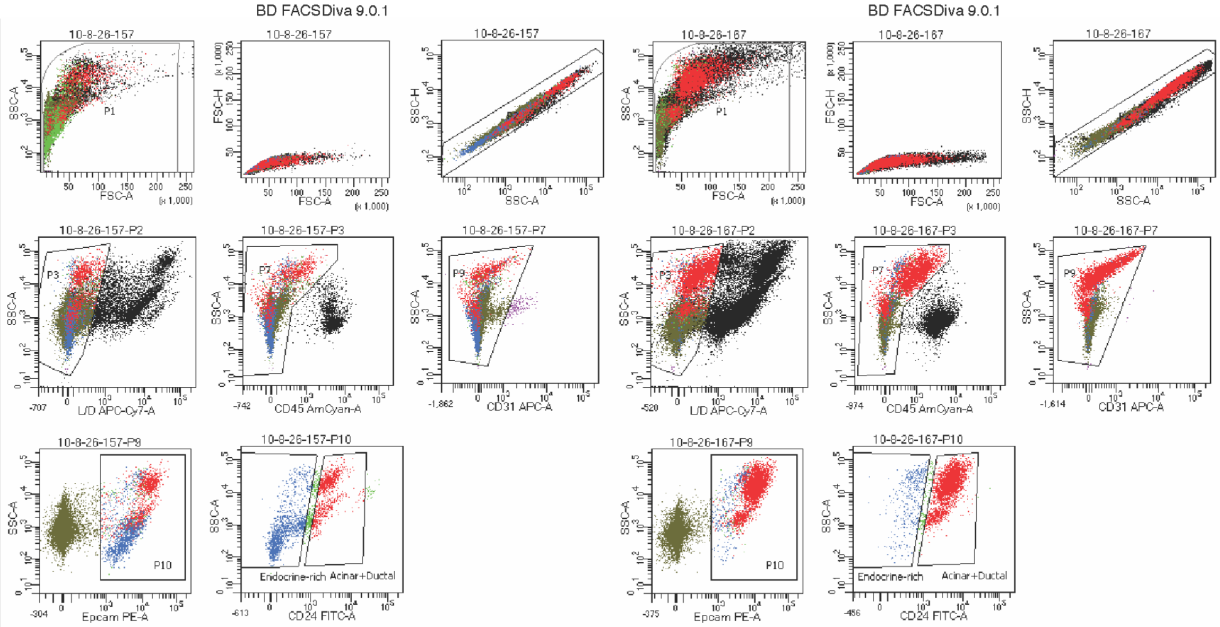


Tube: 157

| Population | #Events | %Parent | %Total |
| --- | --- | --- | --- |
| All Events | 50,000 | #### | 100.0 |
| P1 | 49,827 | 99.7 | 99.7 |
| P2 | 49,764 | 99.9 | 99.5 |
| P3 | 43,953 | 88.3 | 87.9 |
| P7 | 42,045 | 95.7 | 84.1 |
| P9 | 41,866 | 99.6 | 83.7 |
| P10 | 2,944 | 7.0 | 5.9 |
| Endocrine-rich | 1,553 | 52.8 | 3.1 |
| Acinar+Ductal | 1,061 | 36.0 | 2.1 |

Tube: 167

| Population | #Events | %Parent | %Total |
| --- | --- | --- | --- |
| All Events | 50,000 | #### | 100.0 |
| P1 | 49,401 | 98.8 | 98.8 |
| P2 | 49,170 | 99.5 | 98.3 |
| P3 | 23,903 | 48.6 | 47.8 |
| P7 | 16,866 | 70.6 | 33.7 |
| P9 | 16,846 | 99.9 | 33.7 |
| P10 | 4,027 | 23.9 | 8.1 |
| Endocrine-rich | 427 | 10.6 | 0.9 |
| Acinar+Ductal | 3,465 | 86.0 | 6.9 |

**Supplemental Fig. 2 | Flow cytometry plot for cortex nuclei sorting.**

a) Whole pancreas gating strategy for collection of bulk population (Singlets>Live cells), CD24 low population (Singlets>Live cells>CD45->CD31->EpCAM+>CD24 low), and CD24 high population (Singlets>Live cells>CD45->CD31->EpCAM+>CD24 high).

b) Representative plots generated in BD FACSDiva 9.0.1 show 50,000 events. Nuclei were sequentially gated on the basis of FSC-Area/SSC-Area ratio, SSC-Area/SSC-Height ratio, Live/Dead APC-Cy7-Area/SSC-Area ratio, CD45 AmCyan-Area/SSC-Area ratio, CD31 APC-Area/SSC-Area ratio, EpCAM PE-Area/SSC-Area ratio, and CD24 FITC-Area/SSC-Area ratio. Both columns demonstrate the gating strategy on a dual AAV-KP1 ABE7.10 treated sample. Endocrine-rich and Acinar+Ductal pass through all gates and are sorted off CD24 FITC-Area/SSC-Area ratio. This sorting strategy was used for all pancreas sorting experiments.

**Supplemental Table 1 | High-throughput sequencing primers.**

| | |
|---|---|
| *WFS1*-exon8-W540-Fwd | ACACTCTTTCCCTACACGACGCTCTTCCGATCTNNNN<br>CCTCAACGTCAGCGTCCCGT |
| *WFS1*-exon8-W540-Rev | TGGAGTTCAGACGTGTGCTCTTCCGATCT<br>GAACTGCAGCACGCCCACCA |
| *Wfs1*-exon8- W542-Fwd | ACACTCTTTCCCTACACGACGCTCTTCCGATCTNNNN<br>CTCCCCTGCCTGCTCTATGTC |
| *Wfs1*- exon8-W542-Rev | TGGAGTTCAGACGTGTGCTCTTCCGATCT<br>ATCGGGCAAACTGCACCGT |
| OT1-chr4_78541037-78541437_Fwd | ACACTCTTTCCCTACACGACGCTCTTCCGATCTNNNN<br>TGTTCAACTCCTGTCCTGATAC |
| OT2-chr14_96404621-96405021_Fwd | ACACTCTTTCCCTACACGACGCTCTTCCGATCTNNNN<br>TTAGGTAAGTCTCAGACCAGTTT |
| OT3-chrY_315190-315590_Fwd | ACACTCTTTCCCTACACGACGCTCTTCCGATCTNNNN<br>TGTGTGTGTGTGTGTGTCT |
| OT4-chrX_81315611-81316011_Fwd | ACACTCTTTCCCTACACGACGCTCTTCCGATCTNNNN<br>CTGAAGGCTGTTGTTCAGATTC |
| OT5-chrX_81082768-81083168_Fwd | ACACTCTTTCCCTACACGACGCTCTTCCGATCTNNNN<br>GGGTGTTCCACTGATGTAGT |
| OT6-chrX_155154953-155155353_Fwd | ACACTCTTTCCCTACACGACGCTCTTCCGATCTNNNN<br>GGGTGTTCCCTTGATGTAGTA |
| OT7-chr9_105269926-105270326_Fwd | ACACTCTTTCCCTACACGACGCTCTTCCGATCTNNNN<br>TGGCAGCAACAAAGTTGAC |
| OT8-chr8_12379664-12380064_Fwd | ACACTCTTTCCCTACACGACGCTCTTCCGATCTNNNN<br>GGTGTCCTTGGAGTGATGAT |
| OT9-chr8_98007946-98008346_Fwd | ACACTCTTTCCCTACACGACGCTCTTCCGATCTNNNN<br>TCTTGGTCCACTTCGAAACA |
| OT10-chr7_96473897-96474297_Fwd | ACACTCTTTCCCTACACGACGCTCTTCCGATCTNNNN<br>GGCTGTTGTTCAGATTCTGTTG |
| OT11-chr7_26588470-26588870_Fwd | ACACTCTTTCCCTACACGACGCTCTTCCGATCTNNNN<br>TGTGTGTTCCCATCTCATCTC |
| OT12-chr6_161355892-161356292_Fwd | ACACTCTTTCCCTACACGACGCTCTTCCGATCTNNNN<br>AGCAGACACTGAGATGGAAAG |
| OT13-chr4_113841176-113841576_Fwd | ACACTCTTTCCCTACACGACGCTCTTCCGATCTNNNN<br>TACAATCGAGTCTAAAGTGCCA |
| OT14-chr3_123318330-123318730_Fwd | ACACTCTTTCCCTACACGACGCTCTTCCGATCTNNNN<br>CCAGGCAAGCAAACTGAATTA |
| OT15-chr3_123638719-123639119_Fwd | ACACTCTTTCCCTACACGACGCTCTTCCGATCTNNNN<br>TCCACTGGTGAGGGATACT |
| OT16-chr3_25800314-25800714_Fwd | ACACTCTTTCCCTACACGACGCTCTTCCGATCTNNNN<br>GCTTGCAGTTCAGAGAAGAAAG |

| | |
|---|---|
| OT17-chr21_33351407-33351807_Fwd | ACACTCTTTCCCTACACGACGCTCTTCCGATCTNNNN<br>CTGCCCAGCCAGTCTGTA |
| OT18-chr20_20965008-20965408_Fwd | ACACTCTTTCCCTACACGACGCTCTTCCGATCTNNNN<br>GAGGTTGAGGCAGGAGAAT |
| OT19-chr2_191390884-191391284_Fwd | ACACTCTTTCCCTACACGACGCTCTTCCGATCTNNNN<br>CAATAGACGATACGAGCAGGTAG |
| OT20-chr16_73226361-73226761_Fwd | ACACTCTTTCCCTACACGACGCTCTTCCGATCTNNNN<br>ACACATGTTGTTCTAAGCTGAC |
| OT21-chr15_89766696-89767096_Fwd | ACACTCTTTCCCTACACGACGCTCTTCCGATCTNNNN<br>CAACTTGTCAGTCCTTCTCCT |
| OT22-chr15_38788944-38789344_Fwd | ACACTCTTTCCCTACACGACGCTCTTCCGATCTNNNN<br>CCTGCCGTCTAGGTTTGAA |
| OT23-chr15_81917390-81917790_Fwd | ACACTCTTTCCCTACACGACGCTCTTCCGATCTNNNN<br>CATGTTTCCTTGAGTTCTGTG |
| OT24-chr14_35730839-35731239_Fwd | ACACTCTTTCCCTACACGACGCTCTTCCGATCTNNNN<br>TGTCCCATAGAGTGTTCTTCTG |
| OT25-chr13_51923101-51923501_Fwd | ACACTCTTTCCCTACACGACGCTCTTCCGATCTNNNN<br>GAGCTGGCTGGATGATTCT |
| OT26-chr10_133532683-133533083_Fwd | ACACTCTTTCCCTACACGACGCTCTTCCGATCTNNNN<br>CTTTCTACACTACTTGCCTGGA |
| OT27-chr10_48579479-48579879_Fwd | ACACTCTTTCCCTACACGACGCTCTTCCGATCTNNNN<br>TTTGCCTGGTCTTTCCATTTG |
| OT28-chr1_55829061-55829461_Fwd | ACACTCTTTCCCTACACGACGCTCTTCCGATCTNNNN<br>CTCTAGGATTCTGGTTGGTGAC |
| OT29-chr1_10719928-10720328_Fwd | ACACTCTTTCCCTACACGACGCTCTTCCGATCTNNNN<br>CAGAGATATGGTGCCTGAACA |
| OT1-chr4_78541037-78541437_Rev | TGGAGTTCAGACGTGTGCTCTTCCGATCT<br>CGTTCAAAGGTGCTAAAGTCAA |
| OT2-chr14_96404621-96405021_Rev | TGGAGTTCAGACGTGTGCTCTTCCGATCT<br>AAATCCTCCTGCAAGTGTTTC |
| OT3-chrY_315190-315590_Rev | TGGAGTTCAGACGTGTGCTCTTCCGATCT<br>CCACATCCTGTGGTACCTTG |
| OT4-chrX_81315611-81316011_Rev | TGGAGTTCAGACGTGTGCTCTTCCGATCT<br>ACTACAGCTGATGCTCTCTTG |
| OT5-chrX_81082768-81083168_Rev | TGGAGTTCAGACGTGTGCTCTTCCGATCT<br>CACTGCCTGATTCTCCCTATG |
| OT6-chrX_155154953-155155353_Rev | TGGAGTTCAGACGTGTGCTCTTCCGATCT<br>TTGCTGAATGAATGTGGATGT |
| OT7-chr9_105269926-105270326_Rev | TGGAGTTCAGACGTGTGCTCTTCCGATCT<br>CTCACCTACTAGAGCTTCAATGT |

| | |
|---|---|
| OT8-chr8_12379664-12380064_Rev | TGGAGTTCAGACGTGTGCTCTTCCGATCT<br>TTCCTCTGAGTAGCAGGAGA |
| OT9-chr8_98007946-98008346_Rev | TGGAGTTCAGACGTGTGCTCTTCCGATCT<br>CACATGCTGTTGCATTCAGG |
| OT10-chr7_96473897-96474297_Rev | TGGAGTTCAGACGTGTGCTCTTCCGATCT<br>GAGGCTCGCCTTATGAACTT |
| OT11-chr7_26588470-26588870_Rev | TGGAGTTCAGACGTGTGCTCTTCCGATCT<br>CCACCCTCTCCTGATTTAACC |
| OT12-chr6_161355892-161356292_Rev | TGGAGTTCAGACGTGTGCTCTTCCGATCT<br>CTTACCACCCTGCCAAAGA |
| OT13-chr4_113841176-113841576_Rev | TGGAGTTCAGACGTGTGCTCTTCCGATCT<br>CCTGTTATTCCTTTGACACACC |
| OT14-chr3_123318330-123318730_Rev | TGGAGTTCAGACGTGTGCTCTTCCGATCT<br>GAGACAGACCTGAAACCTTCT |
| OT15-chr3_123638719-123639119_Rev | TGGAGTTCAGACGTGTGCTCTTCCGATCT<br>ATGCTTACCACCGTTCCTC |
| OT16-chr3_25800314-25800714_Rev | TGGAGTTCAGACGTGTGCTCTTCCGATCT<br>CCTTGCTTCTTAATCTTCCCTATTC |
| OT17-chr21_33351407-33351807_Rev | TGGAGTTCAGACGTGTGCTCTTCCGATCT<br>AAACAACCACCACCACCA |
| OT18-chr20_20965008-20965408_Rev | TGGAGTTCAGACGTGTGCTCTTCCGATCT<br>TCTGTTGGATAGTTCTGGTCTG |
| OT19-chr2_191390884-191391284_Rev | TGGAGTTCAGACGTGTGCTCTTCCGATCT<br>TGCCTAGGCCCATGAAAC |
| OT20-chr16_73226361-73226761_Rev | TGGAGTTCAGACGTGTGCTCTTCCGATCT<br>AAGGTGGGAAGTACCATCAA |
| OT21-chr15_89766696-89767096_Rev | TGGAGTTCAGACGTGTGCTCTTCCGATCT<br>GGCAAGGTCACAGAGCA |
| OT22-chr15_38788944-38789344_Rev | TGGAGTTCAGACGTGTGCTCTTCCGATCT<br>TCAGGAGTAGGTGTTGAAAGAG |
| OT23-chr15_81917390-81917790_Rev | TGGAGTTCAGACGTGTGCTCTTCCGATCT<br>ACCCAAGACTGGGTAATTTAT |
| OT24-chr14_35730839-35731239_Rev | TGGAGTTCAGACGTGTGCTCTTCCGATCT<br>TGCCAGTTCCTTTCCATACT |
| OT25-chr13_51923101-51923501_Rev | TGGAGTTCAGACGTGTGCTCTTCCGATCT<br>TGGGCTTTCAACCGATCT |
| OT26-chr10_133532683-133533083_Rev | TGGAGTTCAGACGTGTGCTCTTCCGATCT<br>CAGGCAGGCTGACTTGC |
| OT27-chr10_48579479-48579879_Rev | TGGAGTTCAGACGTGTGCTCTTCCGATCT<br>TTGCATGAACGGCATGTAATAG |

| | |
| --- | --- |
| OT28-chr1_55829061-55829461_Rev | TGGAGTTCAGACGTGTGCTCTTCCGATCT<br>CCTCACGATAAAGGCAGATGA |
| OT29-chr1_10719928-10720328_Rev | TGGAGTTCAGACGTGTGCTCTTCCGATCT<br>GATGGCGATGATGATGACAATG |

**Supplemental Table 2 | qPCR primers.**

| | |
|---|---|
| human_GUSB-Fwd | CGTCCCACCTAGAATCTGCT |
| human_GUSB-Rev | TTGCTCACAAAGGTCACAGG |
| human_WFS1-Fwd | GGCGACACGGATGAAGAACT |
| human_WFS1-Rev | TCGGACGTGATGCCTCTTCT |
| AAV-ITR-Fwd | GGAACCCCTAGTGATGGAGTT |
| AAV-ITR-Rev | CGGCCTCAGTGAGCGA |
| AAV-ITR-probe | FAM-CACTCCCTCTCTGCGCGCTCG-TAMRA |
